# Targeting Mitochondrial Dynamics is Antiarrhythmic in a Human Model of Inflammatory Atrial Fibrillation

**DOI:** 10.64898/2026.12.23.776561

**Authors:** Jordan Thorpe, George Parker, Osvaldo Contreras, Lauren Cook, Sarah E Hancock, Sutapa Saha, David T. Humphreys, Mohammed Atif, Paul E. Young, Valentin Romanov, Monique Bax, Stewart Heitmann, Jeya Ramalingam, Monique Windley, Chris Thekkedam, Nigel Turner, Christopher P. Stanley, Richard P. Harvey, Jamie I. Vandenberg, Adam P. Hill

## Abstract

**BACKGROUND:** Atrial fibrillation (AF) is the most common cardiac arrhythmia and increases the risk of stroke and dementia. Acute, severe inflammation from sepsis or cardiac surgery, triggers new-onset AF within days, far faster than structural remodelling can occur. Whether pro-inflammatory cytokines alone generate re-entrant arrhythmia in human tissue, and whether the earliest changes are pharmacologically reversible, is unknown.

**METHODS:** Human induced pluripotent stem cell-derived (hiPSC) engineered atrial patches and monolayers were exposed to a pro-inflammatory cytokine combination (ICC; IL-1β, IL-6, IL-18, IFNγ, TNFα) for 24 hours. Readouts included multi-electrode array, mesoscopic optical mapping, single-cell RNA sequencing, quantitative proteomics, patch clamp, calcium transient analysis and immunocytochemistry.

**RESULTS:** ICC slowed conduction velocity by 48% and prolonged field potential duration by 26%. No single cytokine reproduced the phenotype. 94% of ICC-exposed atrial patches developed re-entrant arrhythmia within 24 hours. Single-cell transcriptomics showed concordance with tissue samples from AF patients (ρ = 0.33, *P* = 2.6 × 10⁻⁷) and identified suppressed contraction-excitation coupling, oxidative metabolism, and disrupted mitochondrial dynamics as early changes. Co-application of Mdivi-1 and teriflunomide protected the fission-fusion balance, preserved mitochondrial networks and sarcomere organisation, partially restored I_Na_, and increased conduction velocity, reducing arrhythmic rotor sites more than either drug alone (Cohen *d* −2.80 versus −1.41 and −1.50). Pharmacological protection of mitochondrial dynamics also caused a sixfold increase the efficacy of the phase 2 atrial-ion channel directed drug AP30663 in restoring sinus rhythm.

**CONCLUSIONS:** Pro-inflammatory cytokines alone reproducibly generate re-entrant arrhythmia in engineered human atrial tissue within 24 hours, providing a human relevant in vitro arrhythmia model for drugs screening. Preserving mitochondrial network integrity is antiarrhythmic and sensitizes arrhythmic tissue to atrial selective ion channel blockade, identifying mitochondrial fission-fusion modulation as a promising and complementary strategy to ion channel-targeted therapy for rhythm control in AF.

**Novelty and Significance:** *What is Known?:* Atrial fibrillation (AF) is the most common sustained cardiac arrhythmia worldwide and independently increases the risk of stroke, heart failure, cognitive decline and death. Systemic inflammation is a key driver of AF, with sepsis, cardiac surgery and severe respiratory infection associated with new-onset AF. Mitochondrial dysfunction, including a shift towards mitochondrial fission, has been reported in models of AF and during severe inflammation.

*What New Information Does This Article Contribute?:* A rapid (<24 hour) human in vitro model of atrial fibrillation (AF) with re-entrant arrhythmic, generated in the absence of pre-existing fibrosis, or genetic predisposition, with moderate transcriptional concordance with patient samples. The earliest inflammatory changes that drive arrhythmogenesis include mitochondrial fragmentation, sarcomere disorganization, suppressed expression of gene related to electro-mechanical coupling, oxidative and branched-chain amino acid metabolism. Pharmacological stabilization of mitochondrial dynamics is antiarrhythmic. Co-application of Mdivi-1 and teriflunomide acts to prevent or dampen re-entrant rotor activity in an in vitro model of AF. Coapplication with mitochondrial targeting drugs increases the efficacy of KCa2 inhibitor AP30663, which is currently in clinical trials, suggesting that alteration of mitochondrial dynamics is a complementary therapeutic approach.

**Graphical Abstract:** 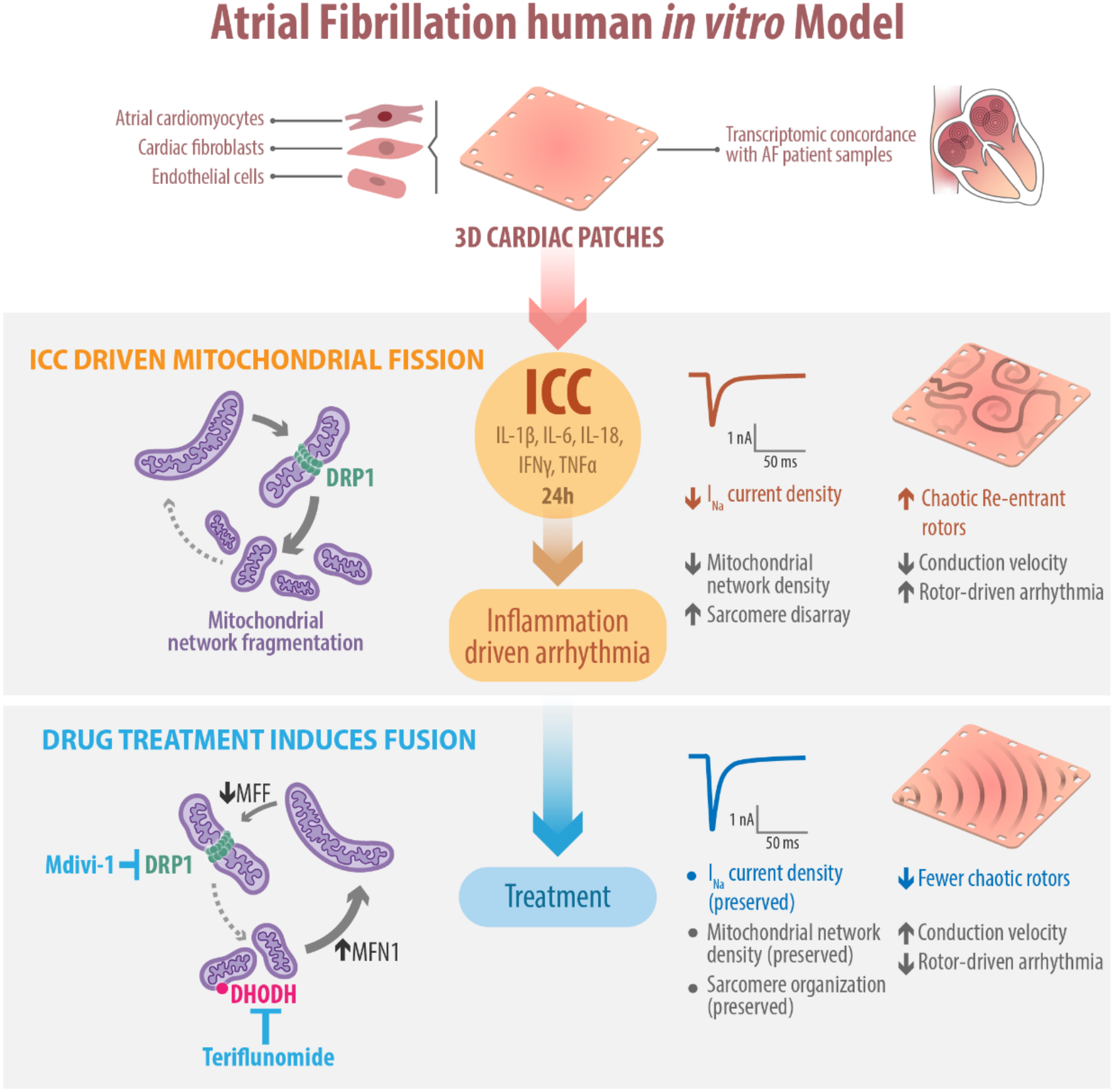

## Introduction

Atrial fibrillation (AF) is the world’s most common clinically significant cardiac arrhythmia. Its prevalence is rapidly increasing, affecting 33.5 million individuals in 2010 and rising to 59 million by 2019, with a lifetime risk after age 45 estimated to be one in three to one in five [1, 2]. The clinical impact of AF is substantial, conferring a 5-fold increased stroke risk, with an independent association with incidence of dementia[3, 4].

Existing rhythm-control therapies do not consistently achieve durable suppression of AF, while progressive structural, electrical and autonomic remodelling promotes arrhythmia persistence and reduces treatment efficacy[5–7]. The use of anti-arrhythmic drugs (AADs) is further constrained by cardiac adverse effects, including bradycardia and potentially fatal pro-arrhythmia, such as QT prolongation-associated torsades de pointes[8]. These risks vary between agents, with several AADs contraindicated in patients with significant structural heart disease or certain forms of heart failure[9]. Extracardiac toxicities, such as those associated with amiodarone, further limit long-term treatment options[10]. Together, these limitations highlight the need for safer and more effective therapeutic approaches that target the mechanisms driving arrhythmic substrate development and progression.

Chronic inflammation plays a key role in AF substrate development, which includes immune cell recruitment, fibrosis, autonomic dysfunction, epicardial adipose dysfunction, and cardiomyocyte electrical remodelling[11]. However, alongside the progressive remodelling that sustains chronic AF, the rapid emergence of new-onset AF (NOAF) during acute inflammatory illness suggests that inflammation may contribute directly to arrhythmogenesis over short timescales. NOAF develops in 10-40% of patients with sepsis, with incidence increasing with severity, and is associated with higher mortality [12]. Similar associations are observed following cardiac surgery and during respiratory infections[13].

Evidence implicating specific inflammatory mediators provides a potential mechanistic link between systemic inflammation and atrial arrhythmogenesis. Circulating interleukin-6 (IL-6) has been associated with AF and NOAF, while elevated tumour necrosis factor alpha (TNFα) has been reported in patients with permanent AF[14, 15]. Experimental studies further implicate TNFα in fibrosis, connexin downregulation and disrupted calcium handling [16, 17].

The NLRP3 inflammasome, which promotes the maturation of interleukin-1β (IL-1β) and interleukin-18 (IL-18), further links inflammatory signalling and atrial remodelling. NLRP3 inflammasome signalling occurs in atrial cardiomyocytes and cardiac fibroblasts, and increased activity has been reported in patients with chronic AF and those developing postoperative AF [18]. Cardiomyocyte-specific constitutive activation of NLRP3 also increases AF inducibility in mice, supporting a causal role for local inflammatory signalling.

Mitochondrial dysfunction may represent an important downstream mediator of inflammation-induced atrial remodelling. In diabetic mice, macrophage-derived IL-1β increases mitochondrial reactive oxygen species (ROS) production, promoting aberrant sarcoplasmic reticulum Ca²⁺ release and increasing AF susceptibility [19]. In rat H9c2 cardiomyoblasts, pro-inflammatory cytokines including TNF-α, IFN-γ and IL-8 induced mitochondrial fragmentation, accompanied by increased levels of the mitochondrial fission regulators phosphorylated DRP1 and FIS1[20]. Consistent with these findings, altered mitochondrial dynamics and fragmentation have been reported in a canine model of AF and patients with longstanding AF[21]. However, whether inflammatory cytokines directly disrupt mitochondrial dynamics in human atrial cardiomyocytes and whether this disruption contributes to the development of an arrhythmogenic substrate remain unclear.

Resolving this uncertainty requires a clearer understanding of the direct contribution of inflammatory mediators to atrial arrhythmogenesis. Clinical associations between circulating cytokines and AF are difficult to disentangle from accompanying metabolic dysfunction, structural heart disease, age-related fibrosis and autonomic dysregulation. Whether defined pro-inflammatory cytokines, alone or in combination, are sufficient to generate an arrhythmic substrate in human atrial tissue models also remains unclear.

In this study, we developed a human in vitro model of inflammatory AF in which pro-inflammatory cytokines induced re-entrant rotor activity in 94% of engineered atrial patches within 24 hours, in the absence of pre-existing fibrosis, genetic predisposition or confounding comorbidities which usually exist in human atrial tissue available for research. Single-cell RNA-sequencing (scRNA-seq) revealed a concordance in gene expression alterations in arrhythmic our cardiac patches with left atrial appendage samples from AF patients, highlighting the applicability of our model to mechanism and drug discovery.

A comparison of non-inflamed to inflamed/arrhythmic cardiac patches in our model revealed marked suppression of gene expression relating to oxidative and branched chain amino acid metabolism, mitochondrial homeostasis, mitochondrial dynamics, including fusion genes (*MFN1, MFN2, OPA1),* and cardiac electro-mechanical coupling as one of the earliest changes underpinning inflammation-induced AF in vitro. Guided by these signatures, we targeted mitochondrial dynamics as a potential antiarrhythmic therapeutic axis and show that combined application of teriflunomide and Mdivi-1 preserved mitochondrial network density, sarcomere integrity, and calcium handling; restored sodium current density (I_Na)_ and conduction velocity and acted as a powerful antiarrhythmic. Furthermore, pharmacological protection of mitochondrial network integrity sensitized fibrillating cardiomyocytes to the phase 2 SK2 channel targeting drug AP30663, boosting its efficacy in reverting tissues to sinus rhythm sixfold (from 8.3% to 50%).

By establishing mitochondrial network preservation as a complimentary strategy to ion channel targeted therapy, our work establishes modulation of mitochondrial dynamics as a non-canonical strategy for preventing the induction of inflammatory AF.

## Methods

### Data Availability

Raw and processed sequencing scRNAseq data generated in this study will be made available via NCBI GEO and proteomics data on Zenodo (10.5281/zenodo.25465381). Data from Gómez-Ochoa SA, Möhn M, Malz MV, Ottenheijm R, Lanzer JD, Wiedmann F, et al. (2025) The transcriptional landscape of atrial fibrillation: A systematic review and meta-analysis, AF consensus can be found here: https://github.com/thelevinsonlab/AF_CS_MA

Other data sets used and analysed in this study are available from the corresponding author upon reasonable request. Expanded methods are provided in the Supplemental Material, and all research materials are listed in the Major Resources Table.

### Human iPSC Atrial Models

Karyotypically normal hiPSC lines 100-C1 (female) and 8-C1 (male) (Stanford Cardiovascular Institute Biobank) and SCTi004-A (male) (STEMCELL Technologies) were maintained in mTeSR PLUS on Matrigel. Atrial cardiomyocytes (aCMs) were differentiated using the published ‘D1RA’ protocol, modified by 2 ng/mL BMP4 at preconditioning and a switch from RPMI1640 to MEM α, no nucleosides (1.8mM calcium) at day 10[22]. Cardiac fibroblasts (CFs) were differentiated as described Zhang et al, and endothelial cells (ECs) using STEMdiff Mesoderm Induction and Endothelial Differentiation kits according to manufacturer’s instructions; both were validated by immunostaining and flow cytometry (Supplemental Figure 1)[23]. For multi-electrode array (MEA) recordings, aCMs, CFs and ECs (80:10:10) were seeded at 80,000 cells/well as 8uL drops onto Matrigel coated 48-well plates (Axion Biosystems). Cardiac patches (∼0.8×0.8cm) were formed by combining day 30 aCMs, CFs and ECs (80:10:10) in a 1.6mg/mL type 1 collagen matrix around 3D printed polydimethysiloxane (PDMS) inserts and cultured for 10 days under dynamic rocking in a palmitate, triiodothyronine and dexamethasone supplemented maturation medium.

### Cytokine and Pharmacological Treatments

The inflammatory cytokine combination (ICC) comprised IL-1β, IL-6, IL-18, TNFα and IFNγ at 10 ng/mL each, applied at full medium exchange for 24 hours. Individual cytokines and combinations were screened identically. Teriflunomide (1.25μM), Mdivi-1 (10μM) or both were co-applied with ICC, against a matched DMSO vehicle. AP30663 (15μM) was applied after rotor induction, with recordings captured immediately prior and four hours later.

### Functional Assessment

Field potentials were recorded on a Maestro-PRO MEA system (Axion Biosystems) at baseline and 24 hours, expressed as a percentage change from baseline per well. Calcium (Cal-520 AM) and voltage (FluoVolt) transients were acquired from single cells at 100FPS on an IC200-KIC kinetic imaging cytometer (Vala Sciences) under 2hz field stimulation, and from cardiac patches and 12-well layers at 500FPS on a BV-XB1 mesoscope (SciMedia). Rotor origin sites were identified by phase mapping and phase singularity detection using in-house MATLAB scripts.

### Patch Dissociation, Viability Assessment and Live-Cell Sorting

Cardiac patches were sectioned and dissociated in two sequential digestions in VCCRI-ZyMix-4, as described previously [24]. Viability was assessed with 0.5 µM calcein-AM and 1 µg/mL propidium iodide (PI), quantification was confirmed by automated counting on a LUNA-FX7 (Logos Biosystems) using acridine orange/PI. Viable single cells were sorted on a BD FACSAria III (100 µm nozzle, ND2 filter) using sequential forward- and side-scatter doublet exclusion followed by calcein-AM-positive, PI-negative gating and collected into 2% BSA in 1× PBS as described [25].

### Statistical Analysis

Analyses were performed in GraphPad Prism and R 4.3.3. Data are presented as mean +/- SD unless otherwise stated. Sample sizes, statistical tests, and multiple comparison procedures are specified in the corresponding figure legends. Unless stated otherwise significance values are; *P < 0.05, **P < 0.01, ***P < 0.001, ****P < 0.0001; ns, not significant.

## Results

### Pro-inflammatory cytokine combinations slow conduction and prolong rate-adjusted field potentials

To create an inflammatory model of AF suitable for anti-arrhythmic drug screening, we tested IL-1β, IL-6, IL-18, TNFα and IFNγ, selected for their documented association with AF [18, 26–29]. To increase physiological relevance, the screen combined atrial cardiomyocytes (aCMs), cardiac fibroblasts (CFs) and endothelial cells (ECs). All three populations were confirmed at day 8 of culture on the MEA plate (experimental end-point) by troponin, vimentin and CD31 staining (Figure 1A, Supplementary Figure 1). Cytokines were applied at 10 ng/ml and screened on multi-electrode array (MEA), with values expressed as percentage change from baseline per well after 24 hours of cytokine incubation.

**Figure 1.**
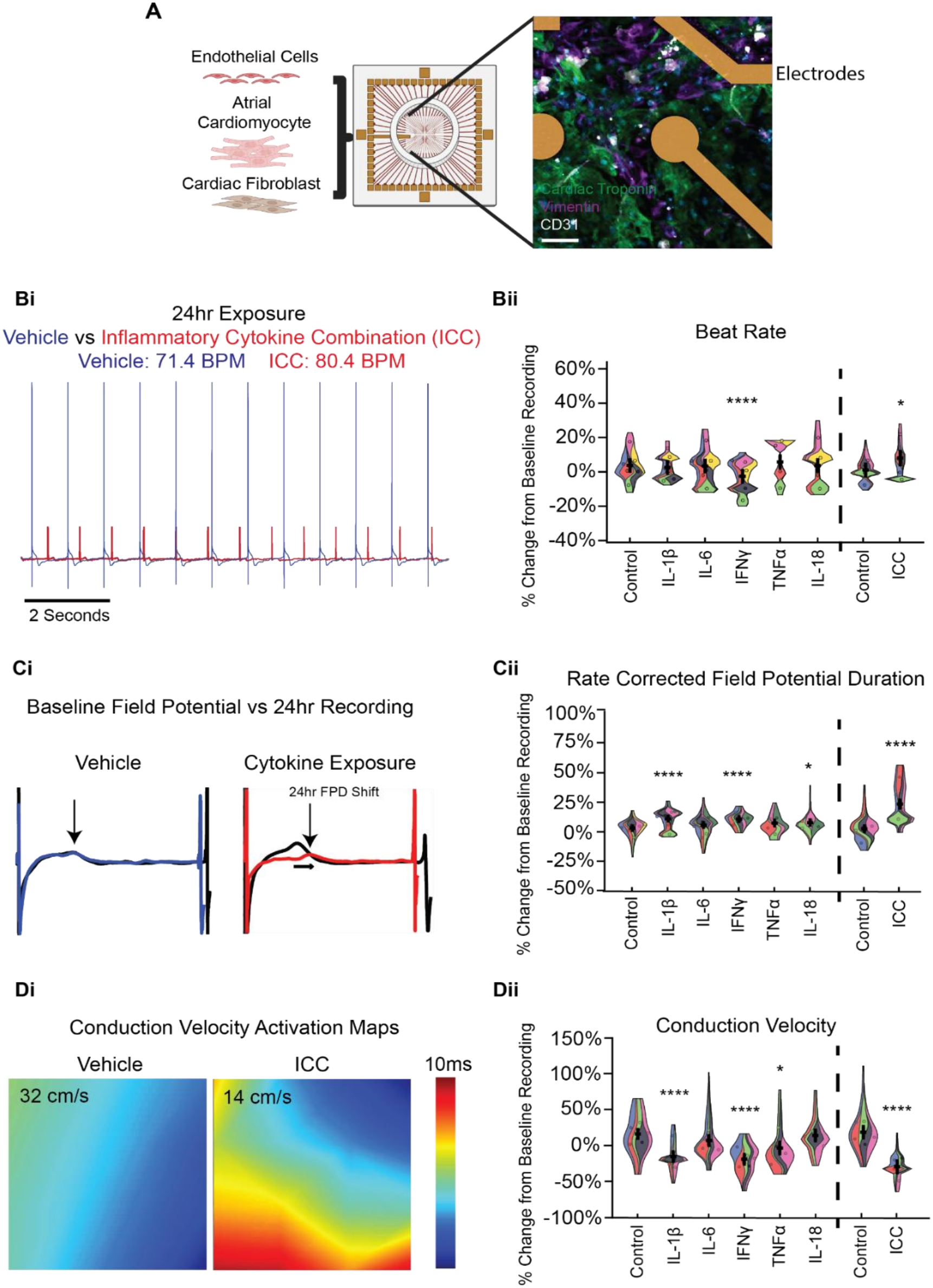
MEA-based screening of pro-inflammatory cytokines for pro-arrhythmic potential. **A,** Experimental workflow and characterization. Human induced pluripotent stem cell-derived atrial cardiomyocytes, cardiac fibroblasts, and endothelial cells were co-cultured in multi-electrode array (MEA) wells for 7 days. Baseline electrophysiological recordings were performed on day 7, followed by a 24-hour cytokine treatment and subsequent recording. Representative immunofluorescence images at day 8 confirm the presence of cardiomyocytes (Cardiac Troponin T; green), fibroblasts (Vimentin; purple), and endothelial cells (CD31; white). **B,** Chronotropic assessment. (i) Representative MEA traces comparing vehicle control to the inflammatory cytokine combination (ICC; 5-cytokine cocktail). (ii) Quantitative analysis of the percentage change in beat rate relative to baseline for individual cytokines and ICC. **C,** Repolarization analysis. (i) Representative overlaid field potential (FP) traces at baseline and 24 hours post-exposure, demonstrating cytokine-induced FP duration (FPD) prolongation. (ii) Quantification of percentage change in Fridericia-corrected FPD (FPDc) from baseline. **D,** Conduction kinetics. (i) Representative activation maps illustrating conduction velocity (CV) in vehicle vs. ICC conditions. (ii) Quantification of percentage change in CV relative to baseline. Data are presented as mean ± SD. N = 6 independent experiments, n = 24–34 replicates across 2 cell lines. Scale bar = 50 µm. Statistical significance was determined by a mixed-effects model. P < 0.05 (*), p < 0.01 (**), p < 0.001 (***), p < 0.0001 (****). **A,** Created in BioRender. Thorpe, J. (2027) https://BioRender.com/mz89dvl

The five-cytokine combination (inflammatory cytokine combination, ICC) exceeded the effect of individual cytokines and of combinations with fewer components. ICC increased beat rate by 8.7% ± 4.7% (representative traces, 71.4 versus 80.4 BPM; Figure 1B(i–ii)), prolonged rate corrected field potential duration (FPDc) by 26.2% ± 6%, and reduced conduction velocity by 47.6% ± 5.6% (vehicle-adjusted). Representative FPD traces at baseline and 24 h are shown in Figure 1C(i), and conduction maps over a 10 ms window for representative vehicle (32 cm/s) and ICC (14 cm/s) wells in Figure 1D(i).

No individual cytokine reproduced the full phenotype. Among single cytokines, the greatest changes in beat rate, FPDc and conduction velocity were produced by IFNγ (−2.6% ± 3.7%), IL-1β (+11.2% ± 3.1%) and IFNγ (−34.6% ± 5.1%, vehicle-adjusted) respectively (Figure 1B–1D). Conduction slowing and repolarisation prolongation scaled with the number of cytokines present (Supplementary Figure 2A–C). A stepwise linear regression that considered the effects of individual cytokines and their two-way interactions found IL-1β, TNFα and IFNγ independently predicted reduced CV, but IL-1β and IFNγ in combination did not provide further reduction to CV (t(500) = 4.60, P<0.001), indicative of a shared mechanism. No cytokine pairings interacted on FPDc, whilst IL-1β and IFNγ interacted significantly to increase beat rate (t(591) = 4.00, P<0.001) (Supplementary Tables A-C).

Optical voltage recordings under 2 Hz pacing confirmed the MEA findings. Only ICC extended APD30 (116.8 ± 12.4 ms versus 98 ± 14.6 ms vehicle; Supplementary Figure 2D). APD90 was prolonged relative to vehicle (208.3 ± 17.2 ms) by every individual cytokine, IL-1β 233 ± 20 ms, IL-6 228.6 ± 21.2 ms, IL-18 226.6 ± 27.4 ms, TNFα 229.6 ± 18.9 ms, IFNγ 236.6 ± 18.9 ms, and to a greater extent by ICC (252.5 ± 9.3 ms). These results demonstrate the importance of cytokines combinations in inducing a pro-arrhythmic phenotype, ICC was therefore taken forward to 3D cardiac patches.

### ICC induces re-entrant arrhythmia in 3D cardiac patches within 24 hours

3D patches containing aCMs, CFs and ECs were of sufficient dimension (∼0.8 × 0.8 cm) to support re-entrant rotor activity. After 10 days of culture, staining for cardiac troponin and CD31 confirmed cardiomyocyte survival and endothelial networks throughout the patch (Figure 2A–B), with qualitative assessment showing endothelial networks crossing between cardiomyocytes and direct contact between CMs, CFs and ECs (Figure 2C).

**Figure 2.**
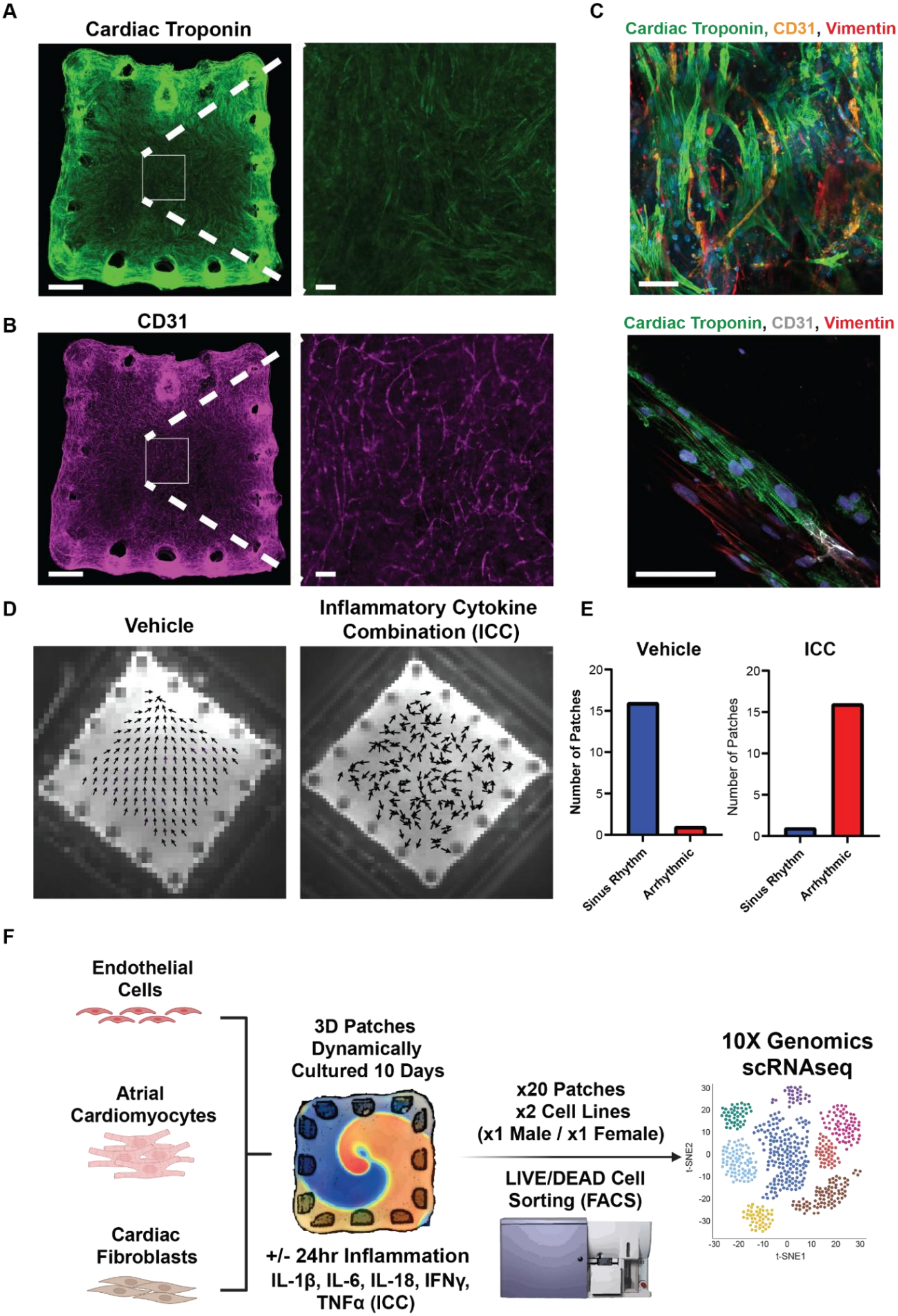
Characterization and Pro-Arrhythmic Modelling of Multicellular 3D Atrial Cardiac Patches. **A-C,** Multicellular Composition and Structural Organization. Representative confocal immunofluorescence images of 3D cardiac patches following 10 days of dynamic culture. Patches are composed of a tri-culture of human induced pluripotent stem cell-derived atrial cardiomyocytes (aCMs), endothelial cells (ECs), and cardiac fibroblasts (CFs). **A,** Full patch and high-magnification imaging of Cardiac Troponin T (green) expression. **B,** Visualization of the integrated vascular-like network by CD31 (magenta) staining. **C,** Triple-labelling of the patch demonstrating the spatial distribution of aCMs (Cardiac Troponin, green), ECs (CD31, gold), and CFs (Vimentin, red). Nuclei are counterstained with DAPI (blue). **D-E,** Electrophysiological Remodelling and Arrhythmogenesis. **D,** Representative activation maps with vector arrows indicating the direction of electrical conduction. In Vehicle conditions (left), patches exhibit uniform, rhythmic conduction (Sinus Rhythm). Following 24-hour treatment with an Inflammatory Cytokine Combination (ICC) (IL-1β, IL-6, IL-18, IFNγ, TNFα), patches demonstrate the formation of a self-sustaining re-entrant rotor, characteristic of atrial fibrillation-like activity. **E,** Quantification of patch rhythmicity. ICC treatment significantly increases the incidence of arrhythmic patches compared to vehicle controls (N = 3, n = 17 patches per condition). **F,** Experimental workflow for multi-omic analysis. Schematic representation of the study design. 3D patches (comprising ECs, aCMs, and CFs) were cultured for 10 days and treated ICC for 24 hours. Post-treatment, patches underwent dissociation and LIVE/DEAD Cell Sorting (FACS) to isolate viable populations for downstream 10X Genomics single-cell RNA sequencing (scRNA-seq) to characterize the molecular signatures of inflammation-induced atrial dysfunction. Scale bars = (A/B) 1 mm, 100 µm (inset), (C) 50 µm. **F,** Created in BioRender. Thorpe, J. (2027) https://BioRender.com/c6cqkfa

After 24 hours, 94.1% of ICC treated patches (16/17) demonstrated chaotic re-entrant activity across the surface, where 5.9% of vehicle patches showed arrhythmic activity (1/17) (Figure 2D–E; Supplementary Videos 1–3).

To evaluate whether re-entrant arrhythmic activity induced by ICC alters gene expression, viable cells (Calcein AM+/PI-) from twenty additional patches were sorted for scRNAseq (Figure 2F). We found that treatment with ICC and dissociation resulted in increased PI+ cell portions, increasing from 2.78% to 18.9% in line 8C1 and from 3.24% to 10.5% in line 100C1 (Supplementary Figure 3A). After quality control, 34,862 cells were selected for downstream analyses: 55% non-proliferating cardiomyocytes (*TNNT2*⁺), 27% fibroblasts (*COL1A1⁺, FN1⁺*), 7.9% mural cells (*RGS5⁺, CSPG4⁺, PDGFRβ⁺*), 8.5% proliferating cells (*TOP2A⁺, CENPF⁺, ZWINT⁺*, predominantly cardiomyocytes) and 1.6% ECs (*PECAM1⁺, CDH5⁺*) (Supplementary Figure 4A–B).

Cardiomyocytes with a non-proliferative gene signature were subset for further transcriptomic analysis (Supplementary Figure 3C). Of these, 97% co-expressed *MYL7* and *MYH6*, 93% expressed *NPPA*, and 17.5% co-expressed the ventricular markers *MYH7* and *MYL2*, enriched in clusters 6 and 9 (Supplementary Figure 4C–D). ICC and vehicle-treated cardiomyocytes overlapped in UMAP space, with clusters 0–5 represented across all conditions (Supplementary Figure 3E–F). Clusters 1–4 showed higher nFeature and %MT content and were enriched for atrial markers (*MYL7, MYL6*) without ventricular marker enrichment and were subset for differential gene expression analysis (Supplementary Figure 4G–H).

### ICC induces interferon, NF-κB and pathological cytoskeletal program and suppresses expression of excitation-contraction genes

Genes changing by >0.5 log₂FC were assessed by over-representation analysis using (Enrichr); all reported terms passed an FDR < 0.05 filter.

Biological Process and Reactome analyses converged on upregulation of immune and inflammatory terms with ICC, including Response to Cytokine, Regulation of Canonical NF-κB Signal Transduction, Innate and Adaptive Immune System, and Apoptotic Process (Figure 3A–B), and on downregulation of Heart Contraction, Aerobic Respiration, Metabolism of Lipids, Mitochondrial Biogenesis, and Respiratory Electron Transport. Cellular Component analysis showed elevated Extracellular Exosome and Cytoskeleton terms with reduced Mitochondrial Matrix and Mitochondrial Inner Membrane (Figure 3C).

**Figure 3.**
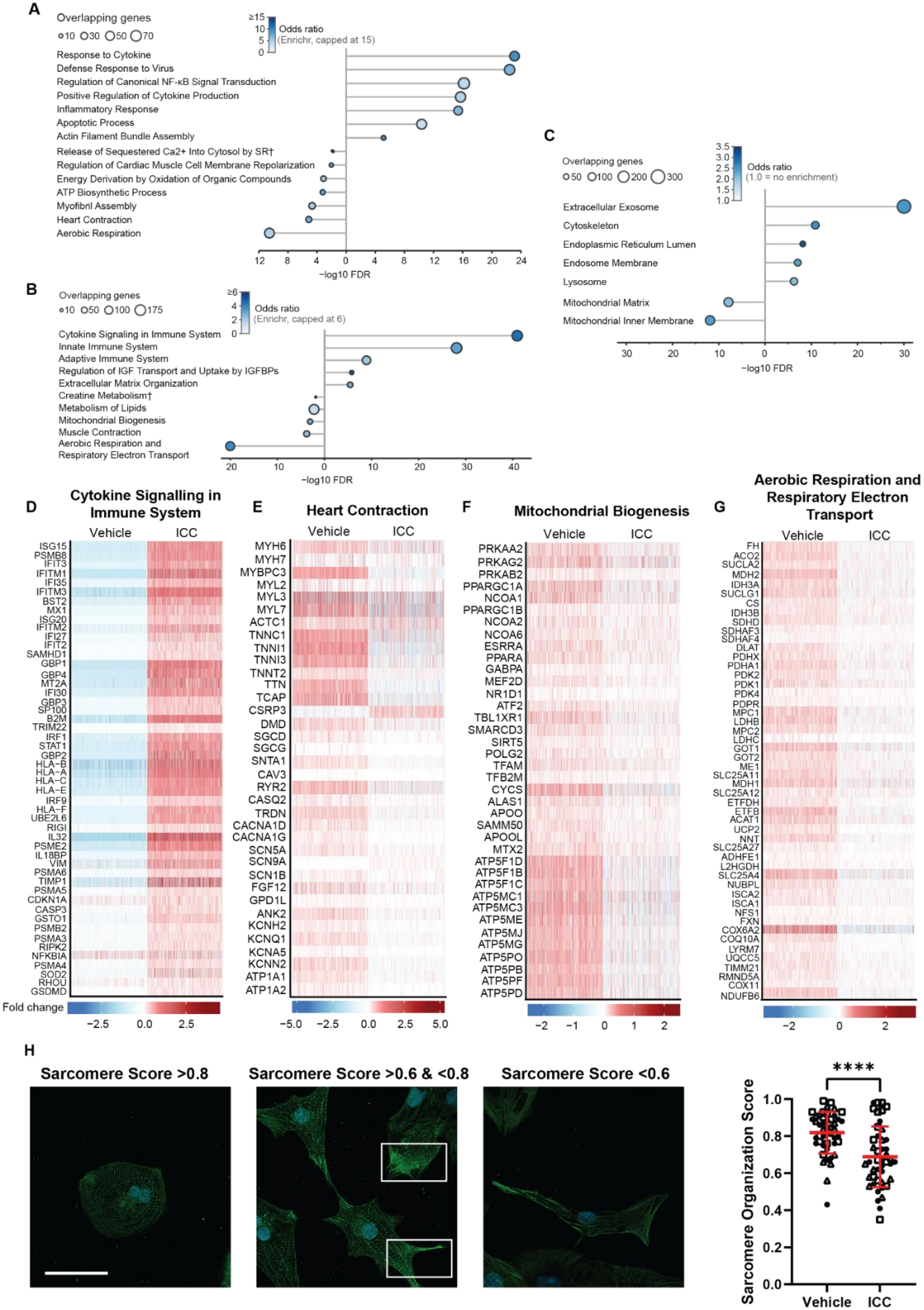
Inflammatory cytokine exposure induces immune and stress related gene activation and suppresses contractile and metabolic gene programs in cardiac patches, with loss of sarcomere organization. Single-cell RNA sequencing (scRNA-seq) was performed on cardiac patches from 2 cell lines exposed to vehicle (non-inflamed control) or an inflammatory cytokine combination (ICC) for 24 hours (n=20 patches total; 5 patches per line per condition). **A-C,** Enrichment analysis (Enrichr) of differentially expressed genes in ICC vs vehicle-treated patches, showing selected Gene Ontology (GO) Biological Process terms **A**, Reactome pathways **B**, and GO Cellular Component terms **C,** Terms enriched among genes upregulated with ICC (right), and terms enriched among downregulated genes (left) as −log10 false discovery rate (FDR). Circle size shows the number of overlapping genes, and color shows the odds ratio. **D-G,** Heatmaps of fold change in expression of genes in selected pathways from B: Cytokine Signaling in Immune System **D,** Heart Contraction **E,** Mitochondrial Biogenesis and **F,** Aerobic Respiration and **G,** Respiratory Electron Transport. Columns are individual cells grouped by condition; rows are genes. **H,** Representative immunofluorescence images of cardiomyocytes stained for cardiac troponin (green) with nuclei counterstained with DAPI (blue), showing cells with high (>0.8), intermediate (>0.6 and <0.8), and low (<0.6) sarcomere organization scores. White boxes highlight regions of sarcomere disorganization. Scale bar, 50 µm. Right, quantification of sarcomere organization score in vehicle and ICC-treated cardiomyocytes, analyzed with MorphoScript. Each symbol is 1 cell, and symbol shape denotes cell line (3 cell lines, 10 images per line per condition). Data are shown as mean±SD. \*\*\*\**P*<0.0001 by paired two-tailed t-test.

Gene-level heatmaps showed near-uniform induction of interferon-stimulated genes (*ISG15, MX1, STAT1)*, antigen presentation machinery (*HLA-A/B/C, B2M)* and proteasome subunits (*PSMA* and *PSMB* families), coupled to coordinated loss of sarcomeric and excitation–contraction coupling transcripts (e.g. *MYH6, TNNT2, TTN, RYR2, SCN5A, KCNA5, GJA5*). Conversely, genes relating to pathological cytoskeleton remodelling uniformly increase in cardiomyocytes, including *ACTA2, TAGLN, VIM*.

### ICC disrupts sarcomere organization

To assess whether the coordinated loss of sarcomeric and excitation-contraction transcripts resulted in protein level differences, we performed staining of TNNT2 in single cardiomyocytes across three cell lines and quantified myofibril organization. Vehicle-treated cardiomyocytes maintained organised sarcomeres (organization score 0.82 ± 0.11), while ICC-exposed cardiomyocytes were significantly more disorganized (0.69 ± 0.16, *P* < 0.0001), suggesting loss of gene expression translated to altered sarcomeric structures at the protein level (Figure 3H).

### Mitochondrial biogenesis, dynamics and metabolism were downregulated by ICC

Our scRNAseq data identified reduced expression of genes related to mitochondrial fusion (*MFN1*, *MFN2*, *OPA1*), alongside regulators of mitochondrial dynamics (*PPP3CA*, *GDAP1*, *RCAN1*, *AKAP1)*. Additionally, the mitochondrial biogenesis axis (*PPARGC1A/B, ESRRA, TFAM*) and tricarboxylic acid cycle (*CS, IDH3A, MDH2*) and electron transport genes (*NDUFB6, COX11*) were downregulated following ICC treatment (Figure 3D–G).

These changes represent a broad and rapid pathological remodelling of gene expression specifically in aCM enriched clusters that had occurred by the time we had detected re-entrant rotor activity, presenting key targets in structural, electrical, metabolic/mitochondrial and inflammatory pathways.

### Transcriptional concordance with AF patient atrial samples

We sought to identify if gene expression changes in our rapid induction inflammation model mimicked those in AF patients. To do this, changes in the iPSC CM model were compared with left and right atrial appendage consensus signatures (L-CS, R-CS) from Gómez-Ochoa et al. (2025), a meta-analysis of 15 studies and 534 atrial samples from 181 individuals in sinus rhythm and 353 with paroxysmal, persistent or permanent AF. Comparisons used the shared genome universe (11,898 genes for left atrial appendage; LAA, 9,253 for right atrial appendage; RAA; Figure 4A).

**Figure 4.**
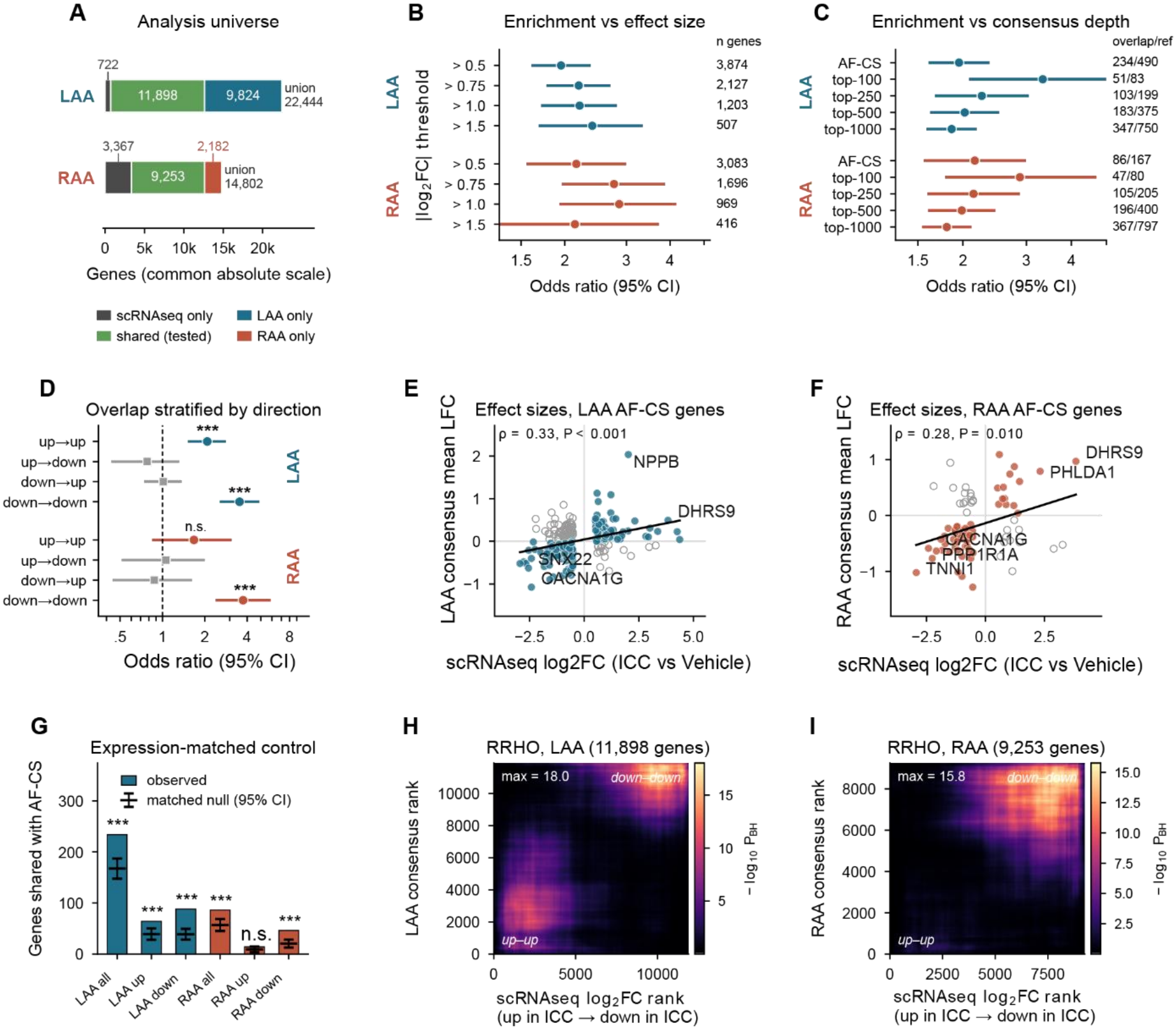
Inflammatory cytokine–induced transcriptional changes in cardiac patches recapitulate atrial fibrillation consensus signature from patient meta-study. Differentially expressed genes from single-cell RNA sequencing (scRNA-seq) of cardiac patches treated with an inflammatory cytokine combination (ICC) vs vehicle were compared with the left and right atrial appendage AF consensus signatures (LAA and RAA AF-CS) of Gómez-Ochoa et al., (2025) **A**, Analysis universe. The figure shows genes detected only by scRNA-seq, genes present only in the consensus signature, and genes shared by both. All comparisons were restricted to the shared genes (11,898 for LAA; 9,253 for RAA). **B,** Odds ratios (95% CI) for overlap between scRNA-seq differentially expressed genes and AF-CS genes, across increasing log2 fold change thresholds. The number of scRNA-seq genes passing each threshold is shown on the right. **C,** Odds ratios (95% CI) for overlap with the full AF-CS and with the top 100 to 1000 ranked consensus genes. The overlap and the number of consensus genes in the shared universe are shown on the right. **D**, Overlap stratified by direction of change (scRNA-seq→consensus). **E** – **F**, Correlation between scRNA-seq log2 fold change (LFC; ICC vs vehicle) and consensus mean log fold change for AF-CS genes in LAA (**E**; n=234) and RAA (**F**; n=86). Filled symbols are direction-concordant genes, and open symbols are discordant genes. Lines show the ordinary least-square fit, and ρ is the Spearman correlation coefficient. (**G)** Number of genes shared with the AF-CS (bars) compared with an expression-matched null distribution random gene sets matched for mean expression; mean and 95% CI). **H** – **I**, Rank–rank hypergeometric overlap (RRHO) maps comparing scRNA-seq and consensus gene rankings for LAA (**K**) and RAA (**L**). Colour shows the −log10 Benjamini-Hochberg–adjusted *P* value, and the maximum value is shown in each panel. Odds ratios and *P* values in **B** - **D** were calculated by Fisher exact test within the shared universe. \**P*<0.05, \*\**P*<0.01, \*\*\**P*<0.001; n.s. indicates not significant.

Alignment increased with log₂FC for both LAA (odds ratio 2.40, 1.70–3.11) and RAA (2.86, 1.95–4.13), with greatest consensus among the top 100 differentially expressed genes (Figure 4B–C). Significant overlap was confined to concordant directional pairings, except for RAA-up versus model-up, no discordant pairing reached significance (Figure 4D). Effect sizes correlated among shared consensus genes (LAA ρ = 0.33, *P* = 2.6 × 10⁻⁷; RAA ρ = 0.28, *P* = 0.010; Figure 4E–F). Overlaps were re-tested against nulls built from 10,000 expression-matched background gene sets, five of six comparisons remained significant (1.40-fold over matched expectation for the full LAA signature, 234 versus 167.3 expected, *P* = 1 × 10⁻⁴; 2.27- and 2.26-fold for the down-in-ICC comparisons, both *P* = 1 × 10⁻⁴), the exception being RAA up-in-ICC (*P* = 0.062; Figure 4G)

When both datasets were compared across their complete rankings, with no significance or effect-size threshold applied to either, rank–rank hypergeometric overlap concentrated in the up–up and down–down quadrants (maximum −log₁₀ *P*_BH_ = 18.0 for LAA, 15.8 for RAA; Figure 4H–I).

Concordant expression changes encompassed genes involved in atrial electrical activity and calcium signalling (*RGS6*, *KCNN2*, *CACNA1D*, *CACNA1G*, *CALM3* and *RCAN1*), inflammatory signalling (*CASP1*, *IL1R1*, *IL6R* and *STING1*), and sarcomeric and metabolic remodelling (*MYH7* and *OXCT1*). Both natriuretic peptide genes (*NPPA* and *NPPB*) were upregulated in our in vitro model and patient LAA, while three additional markers (*IGFBP2*, *COLQ* and *DHRS9*) were upregulated in the model and both patient appendages.

This analysis suggests that changes to gene expression in our in vitro hiPSC-based model holds a moderate alignment with LAA patient samples and therefore may serve as a relevant platform for drug screening and further mechanistic discovery.

### Teriflunomide and Mdivi-1 reduce ICC-induced rotor activity

Fragmentation of the mitochondrial network has been observed in atrial biopsies from patients with AF [21, 30].

To this end, we tested the dihydroorotate dehydrogenase (DHODH) inhibitor teriflunomide at (1.25 μM) and the DRP1 inhibitor Mdivi-1 (10 μM), alone and in combination, on 2D hiPSC-aCM layers exposed to ICC for 24h. Calcium transient activity was tracked across the full 12-well area at 2 ms resolution, and the anti-arrhythmic SK2 channel blocker AP30663 was applied after rotor induction following a baseline recording (Figure 5A). Rotor origin sites were quantified per well and expressed as a percentage of the matched experimental control average, with representative rotor maps in Figure 5B.

**Figure 5.**
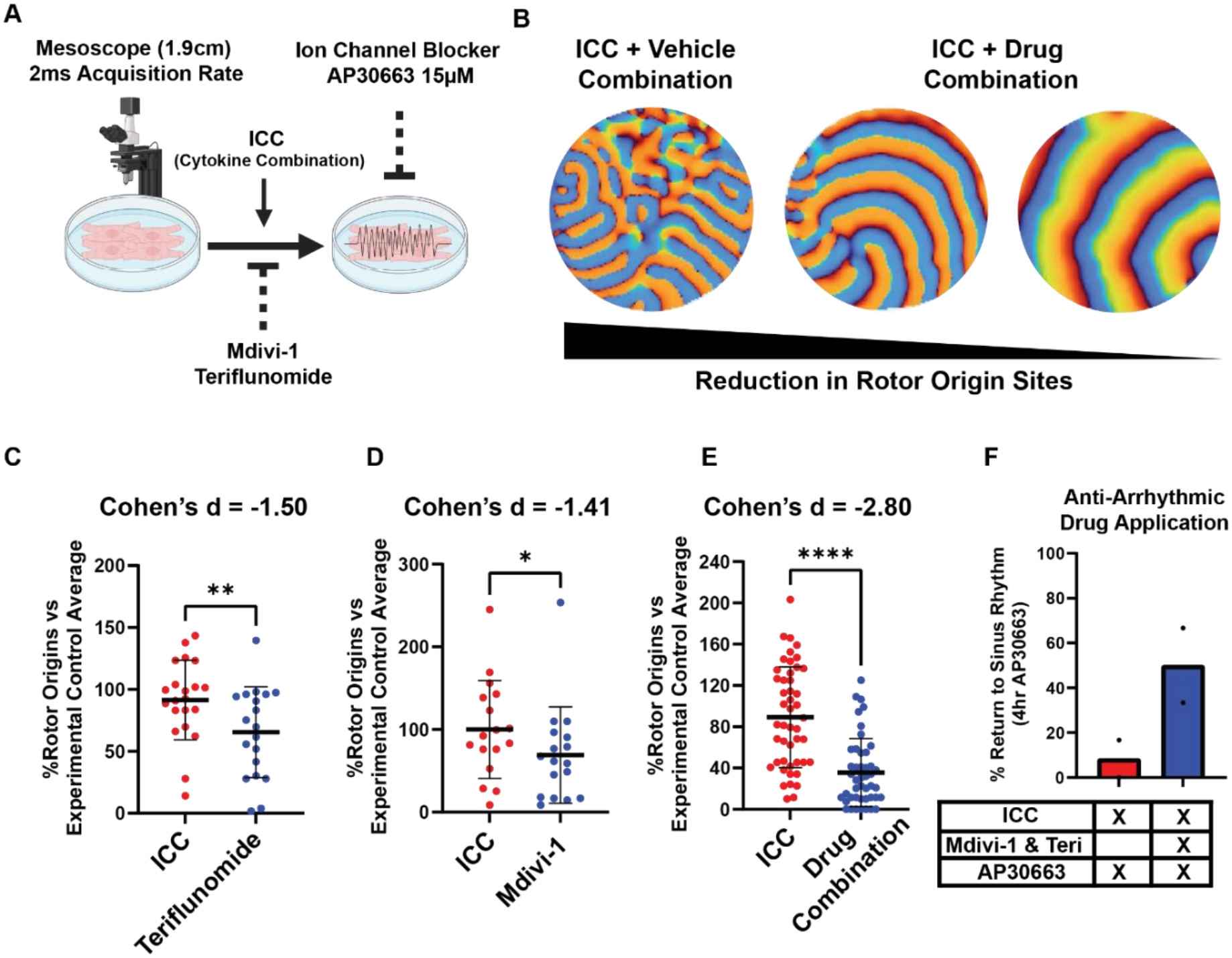
Inhibition of mitochondrial fission and dihydroorotate dehydrogenase reduces rotor origin sites and improves pharmacological cardioversion in an inflammatory model of atrial arrhythmia. **A,** Experimental schematic of human induced pluripotent stem cell (hiPSC)-derived atrial cardiomyocyte monolayers imaged by widefield mesoscope (1.9 cm field of view, 2 ms acquisition rate) and exposed to an inflammatory cytokine combination (ICC) to induce re-entrant arrhythmic activity, in the presence or absence of the dynamin-related protein-1 inhibitor mDivi-1 and the dihydroorotate dehydrogenase inhibitor teriflunomide. The ion channel blocker AP30663 (15 μM) was subsequently applied to test conversion to sinus rhythm. **B,** Representative phase maps of ICC + vehicle and ICC + drug combination (mDivi-1 + teriflunomide) monolayers, illustrating reduction in the number of rotor origin sites. **C-E,** Rotor origin sites, expressed as a percentage of the experimental control average, in ICC-treated monolayers versus **C,** teriflunomide (Cohen *d*=−1.50; N=4 independent differentiations), **D**, Mdivi-1 (Cohen *d*=−1.41; N=3), and **E,** mDivi-1 + teriflunomide (Cohen *d*=−2.80; N=7, three hiPSC lines). Each symbol represents an individual monolayer with mean±SD. \**P*<0.05, \*\**P*<0.01, \*\*\*\**P*<0.0001 by Unpaired Mann-Whitney *t* test (one-tailed). **F,** Proportion of monolayers returning to sinus rhythm within 4 hours of AP30663 (15 μmol/L) application, with and without mDivi-1 and teriflunomide pretreatment as indicated in the table. Bars represent the mean of N=2 independent differentiations. **A,** Created in BioRender. Thorpe, J. (2027) https://BioRender.com/zfmnzbb

Teriflunomide reduced rotor origin sites from 91.5% ± 32.2% in vehicle to 65.4% ± 36.6% in treated layers (*P* = 0.0091, Cohen’s *d* = −1.50; Figure 5C). Mdivi-1 reduced them from 100% ± 59.1% to 69.1% ± 58.4% (*P* = 0.032, *d* = −1.41; Figure 5D). Co-application produced a greater reduction than either compound alone, from 89.32% ± 48.7% to 35.5% ± 33.0% (*P* < 0.0001, *d* = −2.80; Figure 5E), suggesting an additive effect of both small molecules. Sinus rhythm was maintained in 15.6% of combination-treated wells versus 0% in matched experimental controls, and 0% with either drug alone.

### Combination pre-treatment sensitizes layers to AP30663

We further hypothesized that atrial cardiac layers with a protected mitochondrial network would respond better to an atrial targeted ion channel therapy due an improvement to their physiological state. AP30663 (15 μM), a small molecule pan inhibitor of KCa2 currently in clinical trials, was applied for four hours to layers with established rotor activity. Sinus rhythm was restored in 8.3% of vehicle-control wells and 50% of wells pre-treated with teriflunomide and Mdivi-1 (Figure 5F), suggesting that an improved underlying substrate could be complimentary to traditional ion-channel approaches.

### Proteomics reveals Mdivi-1 and teriflunomide treatment on inflamed samples induces a shift toward mitochondrial oxidative metabolism and away from cytoskeletal organization

To uncover what molecular changes underpinned the reduction in re-entrant rotor arrhythmic activity we performed untargeted proteomics of samples we had captured mesoscale optical maps of in figure 5. The combined cell line model identified 201 upregulated, and 188 downregulated proteins with a <0.05 FDR and log2FC >0.585 cut off, with the largest abundance changes labelled in figure 6A. Gene set enrichment converged on upregulated metabolic processes, including Carboxylic Acid Metabolic Process (NES +2.36, *P*adj = 9.81 × 10^-14^), Amino Acid Metabolic Process (NES +2.17, *P*adj = 6.34 × 10^-6^) and Cellular Lipid Metabolic Process (NES +2.01, *P*adj = 5.82 × 10^-6^) (Figure 6B), accompanied by positive enrichment of Mitochondrial Matrix (NES +2.11, *P*adj = 7.44 × 10^-8^), Transferase Complex (NES +1.56, *P*adj = 3.04 × 10^-2^) and Mitochondrial Protein-Containing Complexes (NES +1.45, *P*adj = 0.047) (Figure 6B).

**Figure 6.**
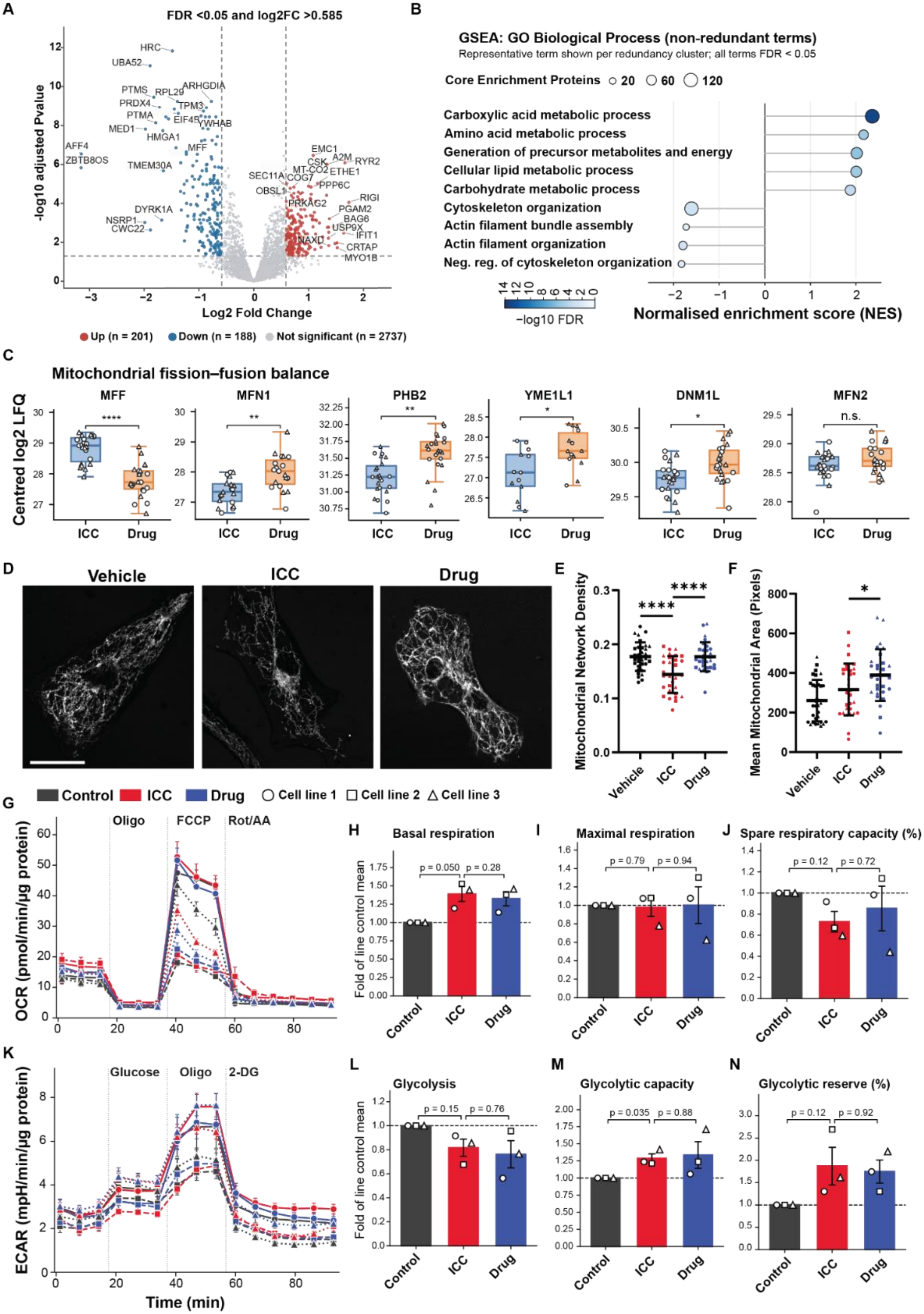
Combined Mdivi-1 and teriflunomide treatment remodels the proteome toward metabolic and mitochondrial network recovery in ICC-treated hiPSC-derived atrial cardiomyocytes. Human induced pluripotent stem cell (hiPSC)–derived atrial cardiomyocytes from the optical mapping experiments in Figure 5 were analyzed by label-free quantitative proteomics (N=4 differentiations, two hiPSC lines, n=46 samples). **A**, Volcano plot of Drug versus ICC. Proteins with Benjamini–Hochberg (BH)-adjusted P<0.05 and |log2 fold change|>0.585 (1.5-fold) are coloured (red, increased; blue, decreased). **B,** Gene set enrichment analysis (GSEA) of Gene Ontology Biological Process terms, Drug versus ICC; one representative term per redundancy cluster is shown (all FDR<0.05). Circle size indicates the number of core enrichment proteins; colour indicates −log10 FDR. **C,** Log2 label-free quantification (LFQ) intensities of mitochondrial fission–fusion regulators. Each point is one sample (non-imputed values only); boxes show median and interquartile range, and whiskers show [1.5× IQR]. Significance annotations are BH-adjusted P values for Drug versus ICC from the proteome-wide limma analysis shown in (A); *FDR<0.05, **FDR<0.01, ****FDR<0.0001. **D,** Representative TOMM20 immunostaining; scale bar, 50 μm. **E-F**, Mitochondrial network density **E,** and mean mitochondrial area **F,** quantified from TOMM20 images (N=3 lines, 10 images per line per condition; each point is one image). *P<0.05, ****P<0.0001; One-way ANOVA with Dunnett multiple corrections. **G–J,** Seahorse Mito Stress Test: oxygen consumption rate (OCR) traces **G,** basal respiration **H,** maximal respiration **I,** and spare respiratory capacity (J). (K–N) Seahorse Glycolysis Stress Test: extracellular acidification rate (ECAR) traces (K), glycolysis (L), glycolytic capacity (M) and glycolytic reserve (N). In H–J and L–N, values are expressed as fold of the within-line Control mean (N=3 lines); bars show mean±SEM, and exact P values are from ratio-paired t-tests with Holm correction. In all panels except C, symbol shape indicates hiPSC line. ICC indicates inflammatory cytokine combination; Drug, Mdivi-1 (10 µM) + teriflunomide (1.25 µM).

### Treatment shifts the fission–fusion balance and protected mitochondrial network density

Proteomic abundance data supported the drug combination target action involving, a shift towards mitochondrial fusion, with mitochondrial fusion protein (MFN1) increased (log₂FC +0.69, *P*adj = 0.004), and MFN2 flat. OPA1 was unchanged, while YME1L1 increased (+0.647, *P*adj = 0.031). DNM1L (DRP1) abundance changed below the abundance cut-off (+0.23, *P*adj = 0.022), as expected for an activity inhibitor (Mdivi-1). MFF, which recruits DRP1 and mediates mitochondrial and peroxisomal fission, decreased markedly (−1.03, *P*adj = 2.91 × 10^-7^), which combined with MFN1 increasing is indicative of a pro-fusion shift (Figure 6C).

We confirmed the shift towards mitochondrial fusion suggested in the proteomics abundance data by staining single cardiomyocytes with translocase of outer mitochondrial membrane 20 (TOMM20) and cardiac α-actinin across three cell lines (representative images, Figure 6D).

Staining identified ICC reduced mitochondrial network density from 0.18 to 0.14 (*P* < 0.0001) against non-inflamed vehicle controls. Co-application of teriflunomide and Mdivi-1 prevented the ICC induced loss of mitochondrial network density (*P* < 0.0001), albeit this was accompanied by an increase in mean mitochondrial area (316.4 vs 389.0 pixels, *P* = 0.046) (Figure 6E-F).

### Treatment expands mitochondrial catabolic enzyme abundance but not electron transport chain protein abundance

Alongside maintained mitochondrial network density, gene set enrichment analysis (GSEA) analysis identified treatment with Mdivi-1 and teriflunomide upregulated the terms, Carboxylic Acid Metabolic Process, which reflected abundance increases across fatty acid β-oxidation (SCP2, ACADSB, ACOX1), amino acid catabolism (ETHE1, NIT2, SLC7A2), and the TCA cycle (IDH3G, DLAT) versus ICC inflamed samples. Full changes listed in Supplementary Table 4.

The Mitochondrial Matrix Cellular Component term was driven by metabolic enzymes, mitochondrial ribosomal subunit abundance as a group was not statistically enhanced, indicative that mitochondrial content did not increase with treatment (median log₂FC +0.184 versus +0.054 background, *P* = 0.069).

In contrast to the coordinated increase in matrix metabolic enzymes, electron transport chain subunits showed no net change (median +0.031 versus +0.054 background; *P* = 0.84). Western blot (N = 6) confirmed proteomic data: ATP5F1A, UQCRC2, SDHB and NDUFB8 were unchanged, and MT-CO2 increased by 10.1% ± 7.1% (*P* = 0.034), consistent with its proteomic log₂FC of +0.73, *Padj* = 1.39 x 10^-5^ (Supplementary Figure 7).

### ICC enhances basal respiration and glycolytic capacity without elevating maximal respiration

To assess whether these proteomic changes were reflected in cellular bioenergetics, we measured oxygen consumption rate (OCR) and extracellular acidification rate (ECAR) under each condition using the Seahorse XF Mito Stress Test and Glycolysis Stress Test, with kinetic traces for OCR and ECAR shown in Figure 6G and K respectively. Relative to the experimental vehicle control (non-inflamed arm), ICC enhanced basal respiration rate (1.39 +/- 0.01, *P* = 0.05), whilst retaining an identical maximal respiration capacity, and non-significant changes to spare respiratory capacity (Figure 6H-J). ICC boosted glycolytic capacity (1.29 +/- 0.06, *P* = 0.035), with no significant changes to glycolytic reserve or glycolysis (Figure 6L-N). Drug treatment (Mdivi-1 and teriflunomide) did not reverse these effects. Absolute values are presented in Supplementary Figure 8.

### Arrhythmic activity was reduced by improved electro-mechanical coupling with treatment

To confirm observed reduced rotor formation and modelled calcium handling we assessed calcium transients in individual hiPSC-aCMs under 2 Hz pacing (representative traces, Figure 7A). Relative to vehicle, ICC extended CTD50 by 7.19% (*P* < 0.0001) and fall time by 9.2% (*P* < 0.0001). Pre-incubation with teriflunomide and Mdivi-1 abolished CTD50 prolongation and reduced fall time extension to 3.7% (*P* = 0.0017) (Figure 7B-C), potentially reducing spontaneous calcium release events caused by diastolic calcium accumulation.

**Figure 7.**
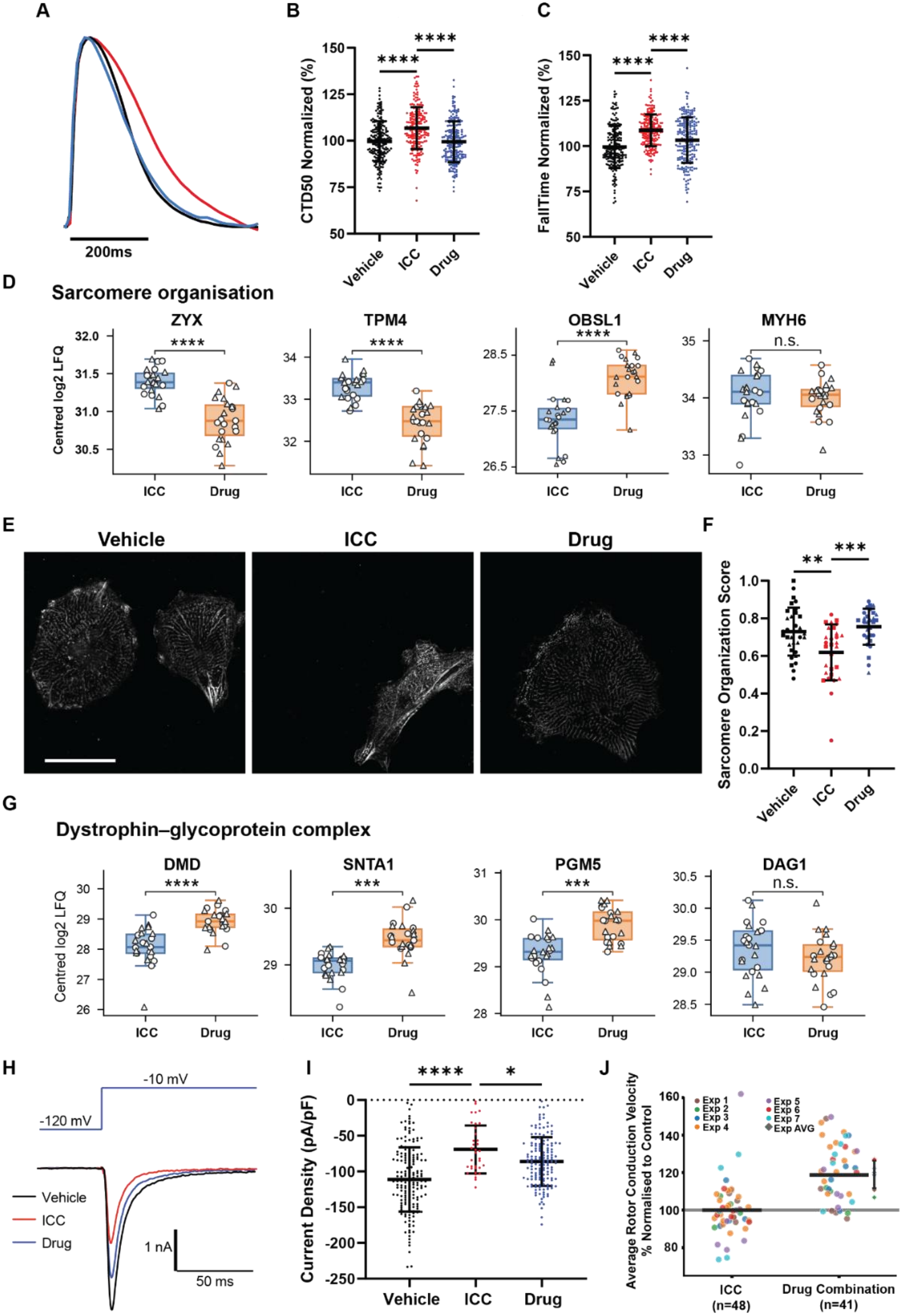
Combined mDivi-1 and teriflunomide treatment prevents pathological alterations to calcium handling and sarcomere organisation whilst enhancing dystrophin-complex abundance and I_NA_ currents to reduce arrhythmic activity. **A,** Overlay of paced calcium transients from vehicle (black), ICC (red), Mdivi-1 (10 µM) + teriflunomide (1.25 µM) treatment (blue). **B-C,** Quantification of single cell paced calcium transients, with calcium duration to 50% decay (CTD50), and calcium transient fall time 10% - 90% respectively. N = 4, 50 randomly selected cells per experiment. **D,** Centred log2 label-free quantification intensities of proteins associated with actin and sarcomere organisation from figure 6 proteomics dataset. **E,** Representative images of cardiac α-actinin staining after 24hr exposure to vehicle control, ICC, or drug combination, scale bar = 50 µm. **F,** Quantification of sarcomere organisation using published Morphoscript. N=3 cell lines, 10 images per cell line quantified. **G,** Centred log2 label-free quantification intensities of proteins associated with dystrophin-glycoprotein complex from figure 6 proteomics dataset. **H,** I_NA_ current density traces obtained from automated high-throughput patch clam, (K) quantification of current density where each dot is an individual cell, N = 1. **J,** Quantification of re-entrant arrhythmia average conduction velocity in ICC and drug treated samples, each dot represents individual wells, N = 7, n = 48 & 41 respectively, across three cell lines. Statistical analysis for C, G, K, One-Way ANOVA with Dunnett multiple-test correction, **E, H,** each point is one sample (non-imputed values only); boxes show median and interquartile range, and whiskers show [1.5× IQR]. Significance annotations are BH-adjusted P values for Drug versus ICC from the proteome-wide limma analysis shown in (A); *FDR<0.05, **FDR<0.01, ****FDR<0.0001.

### Sarcomere protein abundance is preserved with targeted thin filament loss

Having observed ICC-induced sarcomere disarray, we examined how combined Mdivi-1 and teriflunomide treatment affected cytoskeletal protein abundance in ICC-exposed samples. Gene sets related to Cytoskeleton Organisation and Actin Filament Bundle Assembly showed negative enrichment, as did the Cellular Component terms Actin Cytoskeleton, Actomyosin and Actin Filament.

Twenty sarcomeric proteins, including MYL7, MYH6, MYBPC3, ACTN2 and TTN, showed no significant change in abundance with treatment. Three thin filament-associated proteins (TNNI3, TPM3 and PDLIM3) were significantly less abundant. Treatment also reduced the abundance of ZYX and TPM4, which accumulate under stress, and increased the abundance of OBSL1, which links titin to myomesin (Figure 7D).

To confirm if drug treatment prevented the loss of sarcomere organisation we assessed α-actinin staining in individual iPSC-cardiomyocytes. Sarcomeric organisation scores were 0.73 ± 0.13 (vehicle), 0.62 ± 0.15 (ICC) and 0.76 ± 0.09 (drug treated). Both vehicle (*P* = 0.0019) and treatment (*P* = 0.0002) groups were significantly more organised than ICC (Figure 7E-F). Thus, treatment improved both calcium handling and sarcomere organisation in inflamed atrial cardiomyocytes.

### Mdivi-1 and teriflunomide partially restore sodium current density and improve conduction during cytokine exposure

ICC reduced the magnitude of peak sodium current density (I_Na_) in individual iPSC-derived atrial cardiomyocytes, from −111.2 ± 44.9 pA/pF in vehicle controls to −69.2 ± 33.6 pA/pF after cytokine exposure. Cotreatment with Mdivi-1 and teriflunomide partially restored peak I_Na_ density to −86.1 ± 33.6 pA/pF (Figure 7H–I). At the tissue level, conduction velocity was 19% higher with cotreatment than with ICC alone (Figure 7J). Faster conduction provides a plausible electrophysiological explanation for the reduction in re-entry.

The dystrophin–syntrophin complex anchors Na_v_1.5 at the sarcolemma. Proteomics identified increased abundance of three dystrophin-associated proteins with cotreatment (Figure 7G): DMD (log₂FC +0.81, adjusted *P* = 6.24 × 10^-5^), SNTA1 (+0.47, adjusted *P* = 2.43 × 10^-4^) and PGM5 (+0.61, adjusted *P* = 4.26 × 10^-4^). DAG1, UTRN and ITGB1 showed no significant change, while several focal adhesion proteins (ITGA7, ITGB5 and SRC) and cytoskeletal proteins (TPM4, PDLIM1 and SORBS2) decreased in abundance. The increases in dystrophin and syntrophin raise the possibility that enhanced sarcolemmal retention of Na_v_1.5 contributed to the partial recovery of I_Na_.

## Discussion

In this study we have developed a reproducible human in vitro model of inflammation driven atrial re-entrant arrhythmia and used it to identify a new approach to antiarrhythmic therapy through mitochondrial fission-fusion modulation. Mitochondrial networks were maintained by a combination of Mdivi-1 (inhibitor of DRP1-GTPase, whose inhibition prevents mitochondrial fission) and teriflunomide (DHODH inhibitor, whose inhibition leads to mitochondrial fusion). Treatment had broad beneficial effects, including, prevention of sarcomere disarray and calcium transient prolongation, enhanced I_Na_ current density, resulting in increased conduction velocity and ultimately attenuated re-entrant activity.

We demonstrated that preincubation with Mdivi-1 and teriflunomide enhanced the efficacy of phase 2 clinical trial candidate AP30663, a blocker of the small-conductance calcium-activated potassium channel (SK2), in reverting fibrillating models to sinus rhythm. The combination of repurposed, FDA approved drugs (e.g. teriflunomide), with emerging ion channel targeting drugs, represents a promising strategy for acute settings such as post-operative atrial fibrillation (POAF) or new-onset atrial fibrillation (NOAF) in severe inflammatory illness such as sepsis.

### A human model of rapid-onset inflammatory atrial fibrillation

Existing in vitro studies to date have focused on the role of inflammation in ventricular cardiomyocytes, primarily using micro-scale models and have demonstrated that pro-inflammatory cytokines, and combinations of, can result in contractile dysfunction and occasional irregular beat patterns [31, 32]. The importance of generating chaotic re-entrant rotor activity is at the forefront of AF research, with teams utilizing conditionally immortalized human atrial cardiomyocytes in large 2D layers (9.5 – 152 cm^2^) and 3D EHTs (3.14 cm^2^) to advance available models for researchers[33, 34].

However, no existing models have investigated the role of inflammatory cytokines on atrial models at a physical scale that can support the spontaneous generation of chaotic re-entrant arrhythmia, that are thought to pathologically remodel the atria, giving rise to the phrase, AF begets AF [35–37]. Here we measured the induction of AF through tracking re-entrant rotor arrhythmic activity in iPSC-derived atrial cardiac patches (0.64 cm^2^) and 2D models (3.8 cm^2^). The rapid onset (<24 hours) of AF in this model occurs in the absence of fibrosis, or genetic predisposition, which allowed us to study the effects of inflammation & pro-inflammatory cytokines in triggering AF directly.

Comparison between atrial tissue samples from patients with AF and the cardiomyocyte population from our arrhythmic engineered atrial patches demonstrated a concordance in gene expression changes (spearman ρ = 0.33, P = 2.6 x 10^-7)^. Specifically, our model captured key expression changes related to atrial electrical activity and calcium signalling seen in human samples, including *RGS6, KCNN2, CACNA1D, CACNA1G, CALM3* and *RCAN1*. *RCAN1* was identified as the top gene in a module associated with AF severity in human tissue in one study and linked to spontaneous AF mouse models driven by SR leak in another. *RGS6* downregulation has been shown to remove a break on the M2R-I_KACh_ pathway prolonging I_KACh_ through GIRK1/GIRK4, leading to increased susceptibility to AF, and *KCNN2* encoded protein (SK2) is a key target for therapeutic development (AP30663) [38–41]. These shared expression changes potentially reflect the remodelling that occurs as a result of emergent, chaotic rhythms in AF and so highlight the value of an in vitro modelling platform with true, AF-like tachyarrhythmia. This evidence supports our model as a human relevant platform for drug and mechanism discovery.

### Pro-inflammatory cytokines act combinatorially to create the arrhythmic substrate

Existing literature provides associative evidence that sepsis, surgery and severe respiratory infection may precede new-onset AF, with associations commonly drawn between plasma levels of inflammatory factors such as CRP and IL-6 levels with incidence [12, 14]. However, strategies to block individual cytokines are mixed or have failed to translate to clinically meaningful outcomes in AF and major cardiac adverse events[42–44].

In this study we show that combinations of pro-inflammatory cytokines provided additive effects in the formation of a pro-arrhythmic substrate through greater conduction velocity decline and FPDc prolongation versus individual cytokines. This may help explain why the predictive power of individual cytokine biomarkers, and therapeutic approaches that target singular cytokines remain inconsistent in outcomes.

### Earliest remodelling in re-entrant arrhythmia

Our scRNAseq assessment suggests that before structural remodelling and fibrosis occurs, inflammatory driven AF is likely due to a reduction of branched chain amino acid (BCAA) catabolism, oxidative metabolism, mitochondrial maintenance and components responsible for excitation-contraction coupling. These changes coincided with increased interferon and NF-κB programmes. The NLRP3 inflammasome has been identified as functional in atrial cardiomyocytes and directly linked to AF [18, 45]. Our model demonstrated upregulation of inflammasome genes *GSDMD*, *CASP1*, and *PYCARD* at without induction of downstream factors (IL-1β, IL-18), that could indicate a primed state. All components were absent in the proteomic dataset, possibly due to low protein expression levels in cardiomyocytes or the acute nature of the model. Direct probing of NLRP3 inflammasome components and pharmacological blockade in future studies could assess if NLRP3 plays a key role in the observed arrhythmogenesis.

### Inflammation raises basal energetic demand without expanding respiratory reserve

Inflamed samples demonstrated enhanced basal respiration and glycolytic capacity, without an accompanying increase in maximal respiration versus non-inflamed controls. Similarly, enhanced basal respiration and maximal respiration in response to TNFα and IFNγ has been observed in AC-16 cardiomyocytes (human adult ventricular cell line), along with decreased ATP-production [46], while tachypaced HL-1 cardiomyocytes show increased mitochondrial network fragmentation and reduced ATP production, without a reduction in ETC complex abundance[30].

The metabolic effects observed here might be considered relatively minor in the context of the broad changes observed in genes associated with TCA cycle and electron transport. It is important to note that due to the spatial constraints of wells on the Seahorse assay plates, metabolic assessment was necessarily performed on non-fibrillating cardiomyocytes, meaning we did not capture metabolic stress and remodelling that occurs due to a persistent chaotic and tachycardic workload.

Conversely, alterations to gene expression were recorded from our atrial patches demonstrating persistent re-entrant arrhythmic activity. This again highlights the importance of the presence of tachycardic, re-entrant activity in an in vitro model of AF since models without sustained re-entrant activity and associated metabolic stress/remodelling are likely to underestimate the metabolic component of the arrhythmogenic substrate.

### Modulating fission-fusion balance is anti-arrhythmic

The application of Mdivi-1 or teriflunomide alone was anti-arrhythmic, reducing the number of re-entrant rotors, however the combination was additive with an enhanced effect size (Cohen’s d value of −2.80). Additionally, 15.6% of samples with the combination treatment retained sinus rhythm vs. 0% for the vehicle controls. Proteomic data confirmed the intended drug target signature of reduced fission (MFF down) and enhanced fusion (MFN1 & YME1L1 up), confirmed by TOMM20 mitochondrial staining which showed mitochondrial network densities equivalent to non-inflamed controls.

Previous work has demonstrated the importance of organelle organisation and co-localisation within AF patient samples, with work highlighting the importance of sarcoplasmic reticulum and mitochondrial co-localisation[47]. Whilst organelle co-localisation was not assessed in this study, the anti-arrhythmic effect of mitochondrial network stabilisation is coherent with previous findings. The pronounced downregulation of MFF and reduced arrhythmia burden in this study is consistent with the recently described role of MFF as a pro-ferroptotic amplifier. Dai et al. identified MFF phosphorylation at Ser155 as a key driver of an DRP1-dependent ferroptosis and demonstrated this mechanism is induced by cardiac ischaemia-reperfusion which then drives organelle fragmentation and cell death[48].

### Mitochondrial protection upregulates dystrophin-complex, restores I_Na_ currentand improves conduction velocity to limit re-entrant arrhythmia

In the presence of drug treatment, components of the costameric dystrophin-syntrophin complex (DMD, SNTA1, PGM5) were upregulated relative to the inflamed state. The dystrophin complex transmits force laterally from the Z-disc to the sarcolemma, protects against contraction-induced mechanical stress, and anchors Nav1.5 (the channel carrying I_Na_) at the lateral membrane [49–51]. We therefore reasoned that increased I_Na_ density (and a resulting increase in conduction velocity) may be an electrophysiological mechanism contributing to the antiarrhythmic effect of drug treatment.

To test this, we measured I_Na_ in atrial cardiomyocytes and confirmed that the inflammation-induced reduction in I_Na_ density was partially restored by the mitochondrial drugs, and that this restoration resulted in increased conduction velocity in re-entrant rotors, providing functional reversal of the proarrhythmic slowing identified in our initial cytokine screen. Taken together, these data identify dystrophin complex upregulation and I_Na_ restoration as antiarrhythmic mechanisms induced by Mdivi-1 and teriflunomide treatment.

### Targeting mitochondrial dynamics complements SK2 channel blockade by AP30663

There has been considerable work directed at developing atrial-specific antiarrhythmic drugs that avoid the risk of ventricular tachyarrhythmias and torsades de pointes. Candidates have targeted Kv1.5 (MK-0448 & XEND0103), and GIRK1/4 (BMS-914392 & AZD2927), but initial success in animal models failed to translate in human trials [52–55]. The latest atrial-directed candidate is the SK blocker AP30663, which has had promising phase II trial results; 55% of patients in AF were converted to sinus rhythm within 90 minutes[56].

We demonstrated that our treatment, including the FDA approved teriflunomide, enhanced I_Na_ current and sensitized samples to phase-2 clinical trial anti-arrhythmic AP30663 which resulted in a greater percentage of samples returning to sinus rhythm (8.3% to 50%). These results indicate that targeting the underlying pro-arrhythmic substrate could enhance the effectiveness of existing anti-arrhythmic compounds and warrants further investigation.

## Limitations

There were several limitations within this study, primarily we do not determine if the off-target effects of Mdivi-1 and teriflunomide are part of their protective function, or a liability. Additional compounds thought to have greater target specificity, e.g. DRP1i2 or DRP1i27, were not assessed against the Mdivi-1 & teriflunomide combination. Whilst teriflunomide has an established safety profile in patients, and Mdivi-1 has been used for 8-weeks in rodent models with no observed adverse effects[57]. This study assessed outcomes at the 24-hour timepoint, with no investigation of the long-term effects. Proteomics in this study was performed to compare an inflammatory baseline with drug combination treated samples, lacking a non-inflamed control and individual drug arms. This was primarily due to cellular constraints in generating larger models to facilitate re-entrant arrhythmia, a key strength of this work. We acknowledge that as bioreactor cultures and automation become more readily available, we could overcome the cellular constraints to interrogate a greater number of conditions. The model presented allows researchers to rapidly interrogate the effects inflammation specifically in iPSC-derived human atrial tissues but like all iPSC models lacks complex cellular inputs, with the importance of cell types such as autonomic neurons, epicardial adipose tissue, and macrophages known in the development of AF[58–60].

## Conclusions

In summary, we describe a novel model of inflammatory driven re-entrant atrial arrhythmic activity that can be induced within 24 hours, in the absence of fibrosis, or genetic predisposition. The reproducible and spontaneous emergence of AF-like tachyarrhythmia in this model offers a new way to screen anti-arrhythmic drugs in vitro human system for their ability to suppress re-entry.

We show that the earliest changes in iPSC atrial cardiomyocytes are mitochondrial, metabolic and contractile, preceding extensive remodelling of the extracellular matrix. By restoring fission-fusion balance by two complementary angles this phenotype can be attenuated. By doing so we have identified that mitochondrial dynamics is a druggable substrate in the treatment of inflammation-induced arrhythmia, that can also sensitize fibrillating tissue to the phase 2 anti-arrhythmic AP30663. This implies that substrate modification and rhythm control may be complementary rather than alternative strategies, which warrants further investigation.

## Acknowledgments

We acknowledge the Victor Chang Cardiac Research Institute Innovation Centre, funded by the NSW Government, for access to equipment and technical assistance throughout this project.

We thank the Garvan Genomics Platform, Garvan Institute of Medical Research, for providing single-cell sequencing services and technical support, and the Bioanalytical Mass Spectrometry Facility (BMSF), University of New South Wales, for their proteomics sample preparation and services.

We acknowledge BioRender.com for generated graphics within this publication.

## Sources of Funding

This study was supported by a Medical Research Future Fund (MRFF) Stem Cell Therapies Mission scheme (2024443) and by the Non-Animal Technologies Network (NAT-NET) established by the Office for Health and Medical Research, New South Wales Government, Australia (RG241115). O.C. is supported by the Medical Research Future Fund (MRFF) Stem Cell Therapies Mission (2024/MRF2032746); the NSW Health Cardiovascular Research Capacity Program (2026-2029) through a Cardiovascular Early- to Mid-Career Researcher Grant (RG253713); and a joint Medical Advances Without Animals Trust (MAWA) and Rozzoli Family Fund (RFF) Research Grant.

## Disclosures

The authors declare that they have no competing interests.

## Nonstandard Abbreviations and Acronyms

aCM: atrial cardiomyocyte
AA: antimycin A
AF: atrial fibrillation
APD: action potential duration
BCAA: branched-chain amino acid
CF: cardiac fibroblast
CTD: calcium transient duration
CV: conduction velocity
DHODH: dihydroorotate dehydrogenase
DRP1: dynamin-related protein 1
EC: endothelial cell
ECAR: extracellular acidification rate
ETC: electron transport chain
FCCP: Carbonyl cyanide-4-(trifluoromethoxy)phenylhydrazone
FPD: field potential duration
FPDc: rate-corrected field potential duration
ICC: inflammatory cytokine combination
IFNγ: interferon-gamma
IL-1β: interleukin 1 beta
IL-6: interleukin 6
IL-18: interleukin 18
hiPSC: human induced pluripotent stem cell
KCa2: small-conductance Ca^2+^-activated potassium channel
LAA: left atrial appendage
Mdivi-1: mitochondrial division inhibitor-1
MEA: multielectrode array
NLRP3: NLR family pyrin domain containing 3
NOAF: new-onset atrial fibrillation
OCR: oxygen consumption rate
Oligo: oligomycin
RAA: right atrial appendage
Rot: rotenone
scRNA-seq: single-cell RNA sequencing
TNFα: tumour necrosis factor alpha

## Notes

### Competing Interest Statement

The authors have declared no competing interest.

