## Supplementary Figures for "Targeting Mitochondrial Dynamics is Antiarrhythmic in a Human Model of Inflammatory Atrial Fibrillation"

Adam Hill & Jordan Thorpe
Victor Chang Cardiac Research Institute,
405, Liverpool Street
Darlinghurst,
NSW 2010
Australia
E: a.hill@victorchang.edu.au (A.P.H.)
E: j.thorpe@victorchang.edu.au (J.T.)
T: +61 (0)2 9295 8667 (A.P.H.)
F: +61 (0)2 9295 8601

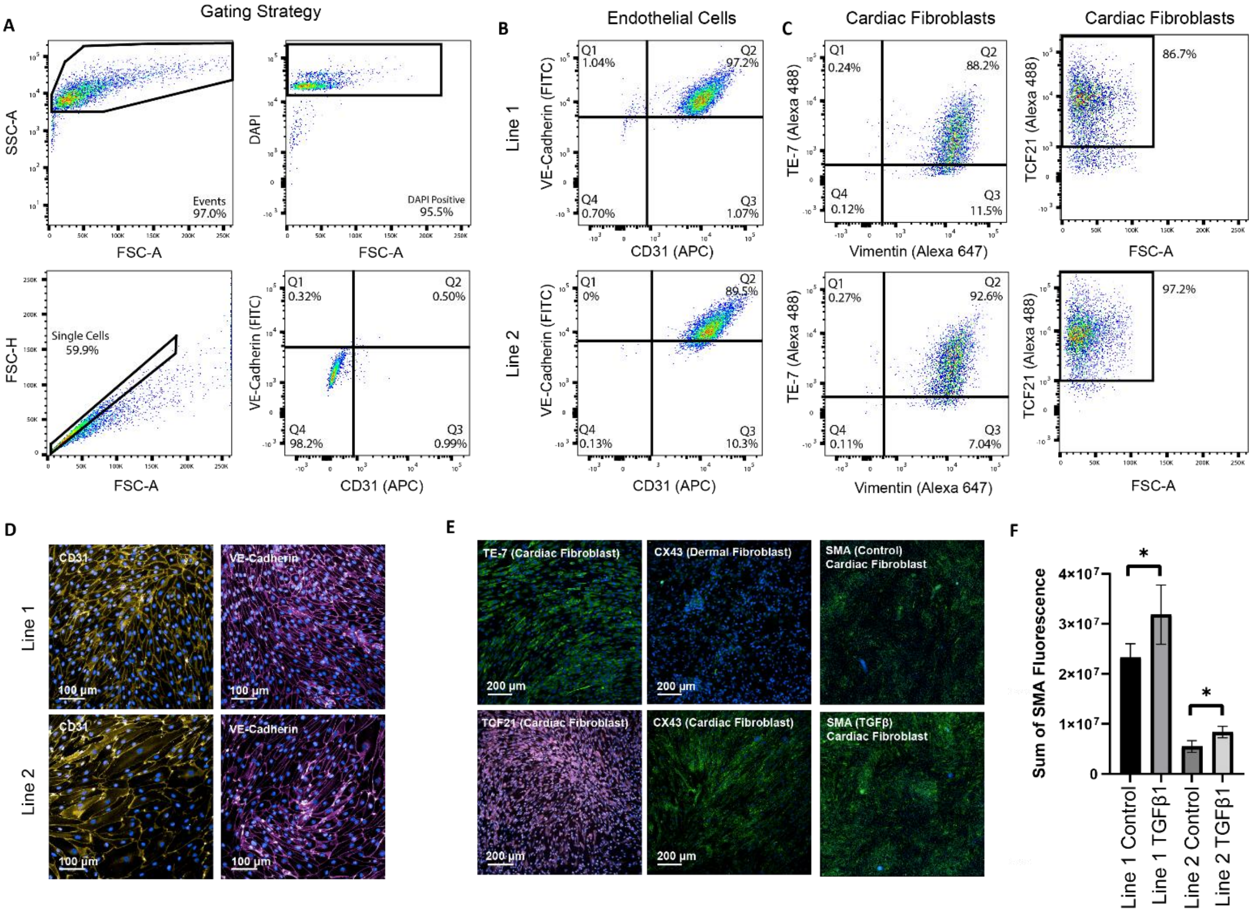


**Supplementary Figure 1**. Characterisation of iPSC-endothelial and cardiac fibroblast cell banks. **A,** Flow cytometry gating strategy. **B,** Endothelial flow cytometry for markers VE-Cadherin and CD31. **C,** Cardiac fibroblast flow cytometry for markers TE-7 dual stained with vimentin, or TCF21 separately. **D,** Confirmatory immunostaining of CD31 and VE-Cadherin in endothelial differentiations. **E,** Confirmatory immunostaining of TE-7, and TCF21. Connexin-43 staining in cardiac fibroblasts versus dermal fibroblast line BJ-5ta, and smooth muscle actin (SMA) in cardiac fibroblasts with or without 10ng/mL transforming growth factor beta-1 (TGF-β1) for 24 hours. **F,** Quantification of total SMA fluorescence in vehicle control and TGF-β1 exposed cultures.

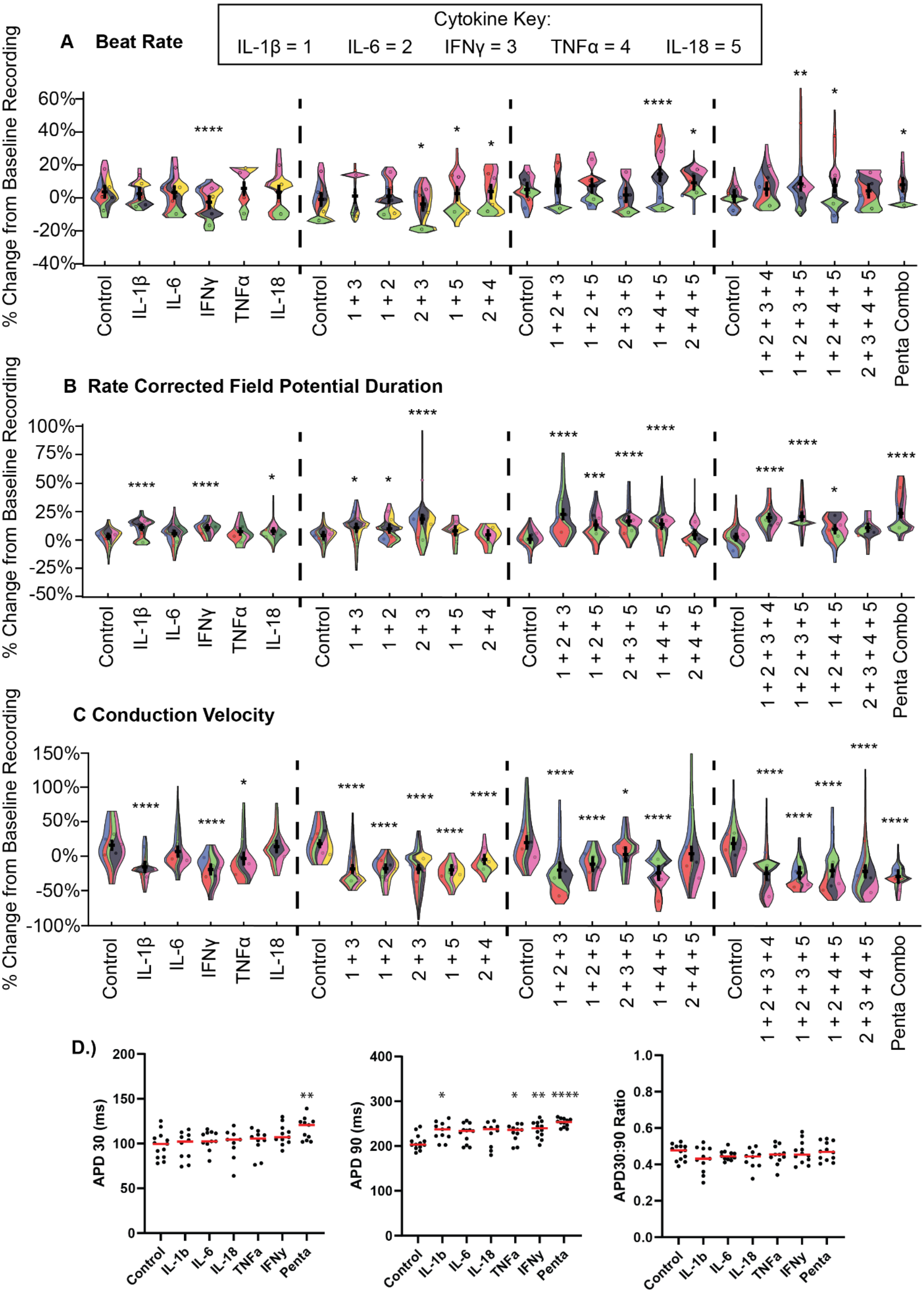

Cytokine Key:
IL-1β = 1
IL-6 = 2
IFNγ = 3
TNFα = 4
IL-18 = 5
A Beat Rate
% Change from Baseline Recording
60%
40%
20%
0%
-20%
-40%
****
*
*
*
****
*
**
*
*
Control
IL-1β
IL-6
IFNγ
TNFα
IL-18
Control
1 + 3
1 + 2
2 + 3
1 + 5
2 + 4
Control
1 + 2 + 3
1 + 2 + 5
2 + 3 + 5
1 + 4 + 5
2 + 4 + 5
Control
1 + 2 + 3 + 4
1 + 2 + 3 + 5
1 + 2 + 4 + 5
2 + 3 + 4 + 5
Penta Combo
B Rate Corrected Field Potential Duration
% Change from Baseline Recording
100%
75%
50%
25%
0%
-25%
-50%
****
****
*
*
*
****
****
***
****
****
****
****
*
****
Control
IL-1β
IL-6
IFNγ
TNFα
IL-18
Control
1 + 3
1 + 2
2 + 3
1 + 5
2 + 4
Control
1 + 2 + 3
1 + 2 + 5
2 + 3 + 5
1 + 4 + 5
2 + 4 + 5
Control
1 + 2 + 3 + 4
1 + 2 + 3 + 5
1 + 2 + 4 + 5
2 + 3 + 4 + 5
Penta Combo
C Conduction Velocity
% Change from Baseline Recording
150%
100%
50%
0%
-50%
-100%
****
****
*
****
****
****
****
****
****
****
*
****
****
****
****
****
****
Control
IL-1β
IL-6
IFNγ
TNFα
IL-18
Control
1 + 3
1 + 2
2 + 3
1 + 5
2 + 4
Control
1 + 2 + 3
1 + 2 + 5
2 + 3 + 5
1 + 4 + 5
2 + 4 + 5
Control
1 + 2 + 3 + 4
1 + 2 + 3 + 5
1 + 2 + 4 + 5
2 + 3 + 4 + 5
Penta Combo
D.)
APD 30 (ms)
200
150
100
50
0
**
Control
IL-1b
IL-6
IL-18
TNFa
IFNy
Penta
APD 90 (ms)
400
300
200
100
0
*
*
**
****
Control
IL-1b
IL-6
IL-18
TNFa
IFNy
Penta
APD30:90 Ratio
1.0
0.8
0.6
0.4
0.2
0.0
Control
IL-1b
IL-6
IL-18
TNFa
IFNy
Penta

**Supplementary Figure 2.** Full multi-electrode array screen of pro-inflammatory cytokines. IL-1β, IL-6, IL-18, TNFα, IFNγ (all 10ng/ml) were screened for their effects on atrial cardiomyocyte, cardiac fibroblast, endothelial cell co-cultures individually and in combination. Baseline recordings were compared to recordings taken 24 hours post-incubation. Functional assessment of **A,** beat rate, **B,** rate-corrected (Fridericia) field potential durations, **C,** conduction velocity, $N = 6$ independent experiments, $n = 24–34$ replicates across 2 cell lines. Statistical significance was determined by a mixed-effects model. $P < 0.05$ (*), $p < 0.01$ (**), $p < 0.001$ (***), $p < 0.0001$ (****). **D,** Atrial cardiomyocytes incubated with individual cytokines or combination paced 2hz and assessed for optical voltage transients; action potential duration 30% of repolarisation (APD30), action potential duration 90% of repolarisation (APD90), and the ratio of APD30:APD90. $N = 3$, $n = 10-12$, statistical significance was determined by one-way ANOVA with Dunnett correction for multiple comparisons.

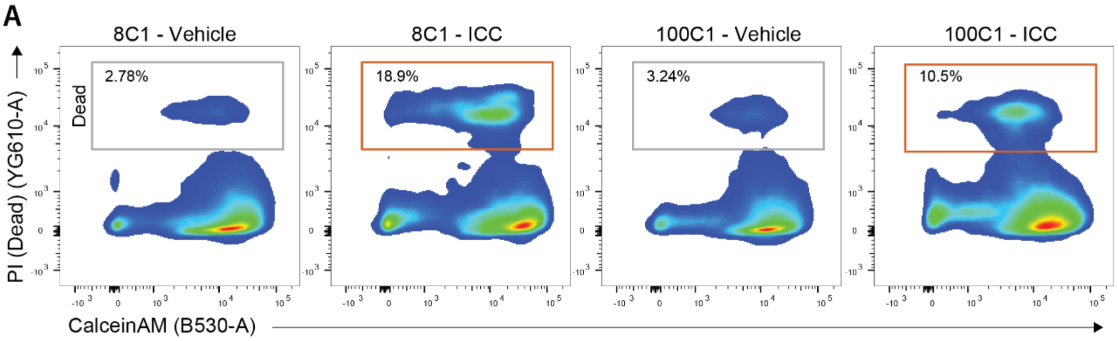


Supplementary Figure 3. Live-dead sorting of cardiac patches for single-cell RNA sequencing

**A,** Representative ow cytometry plots showing live/dead staining using a combination of propidium iodide (PI) and Calcein-AM.

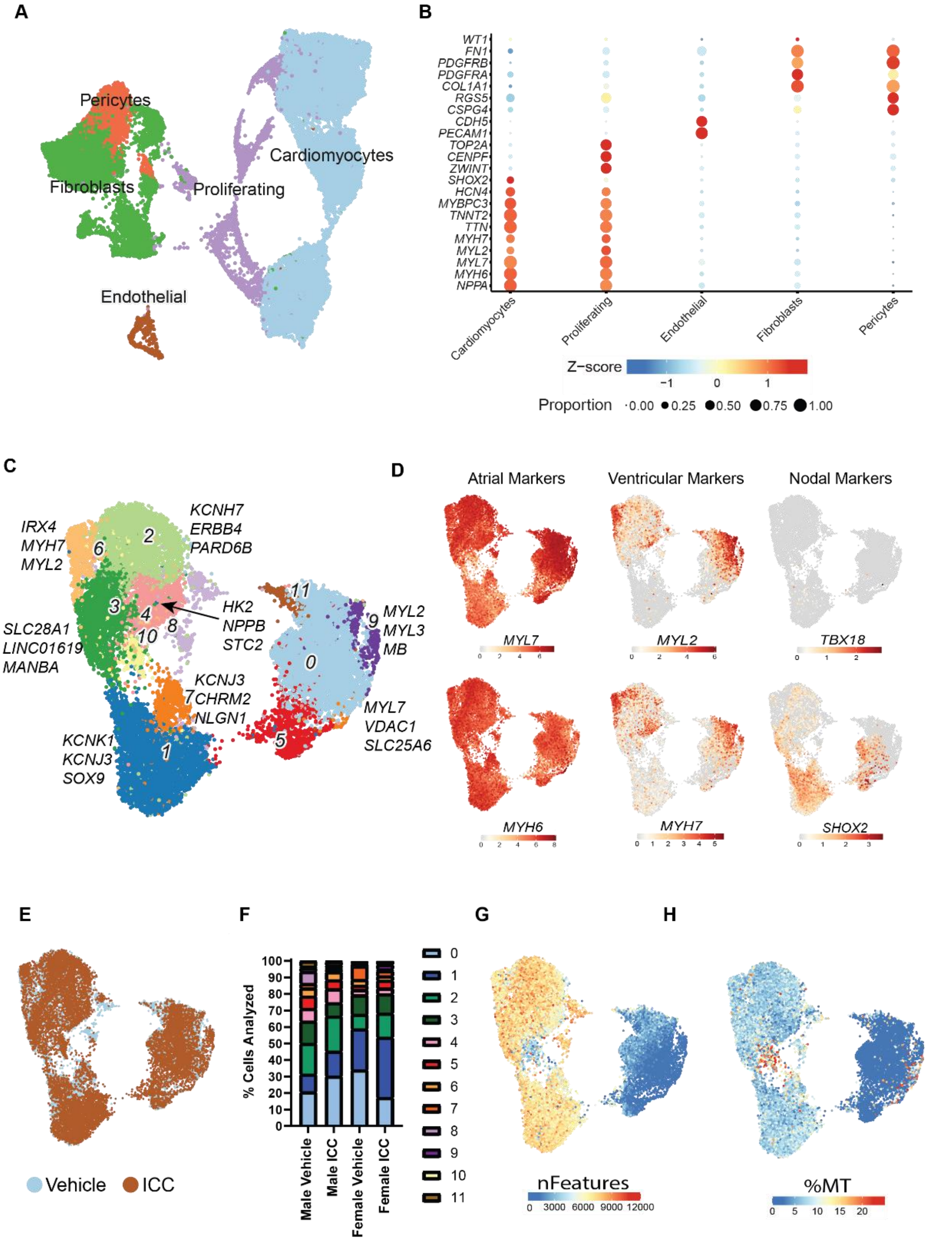


**Supplementary Figure 4.** Single-cell RNA sequencing (scRNAseq) of atrial cardiac patches exposed to vehicle or inflammatory cytokine combination (ICC) for 24 hours. **A,** UMAP with assigned population identities. **B,** Expression of key genes related to each assigned cell population. **C,** UMAP of non-proliferating cardiomyocytes subset. **D,** Visualisation of cardiomyocyte sub-type markers. **E,** Visualisation of vehicle and ICC populations. **F,** Percentage breakdown of each cluster shown in (C) across all conditions. **G,** and **H,** identification of nFeature and % mitochondrial gene content respectively.

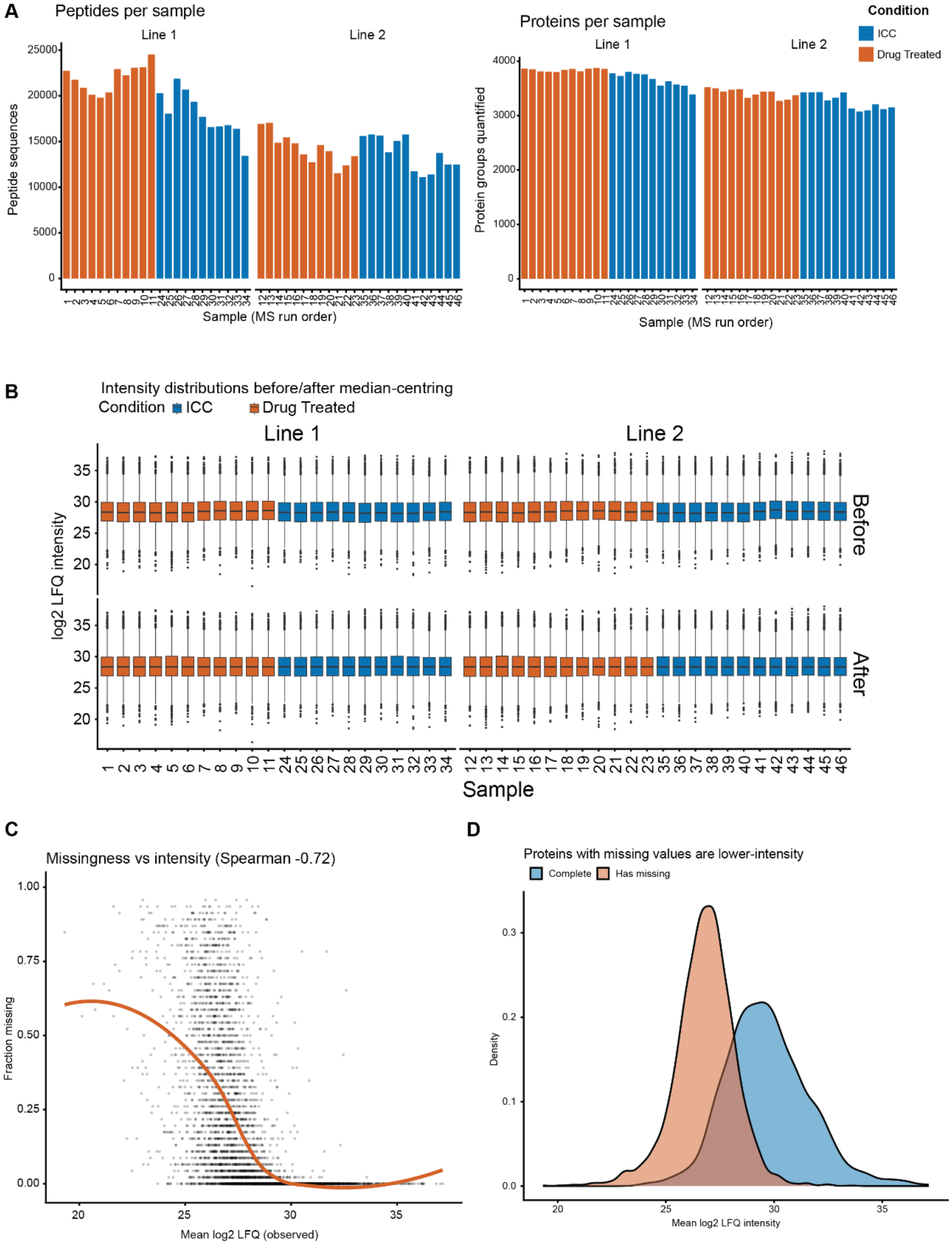


**Supplementary Figure 5.** Quality control metrics for data-dependent proteomics. **A,** Number of peptides recorded and protein groups quantified per sample, samples ordered by MS run order. **B,** Mean-centring of intensity distributions. **C-D,** Per-protein fraction of missing values plotted against mean log2 intensity. n = 46, N = 4, two cell lines used.

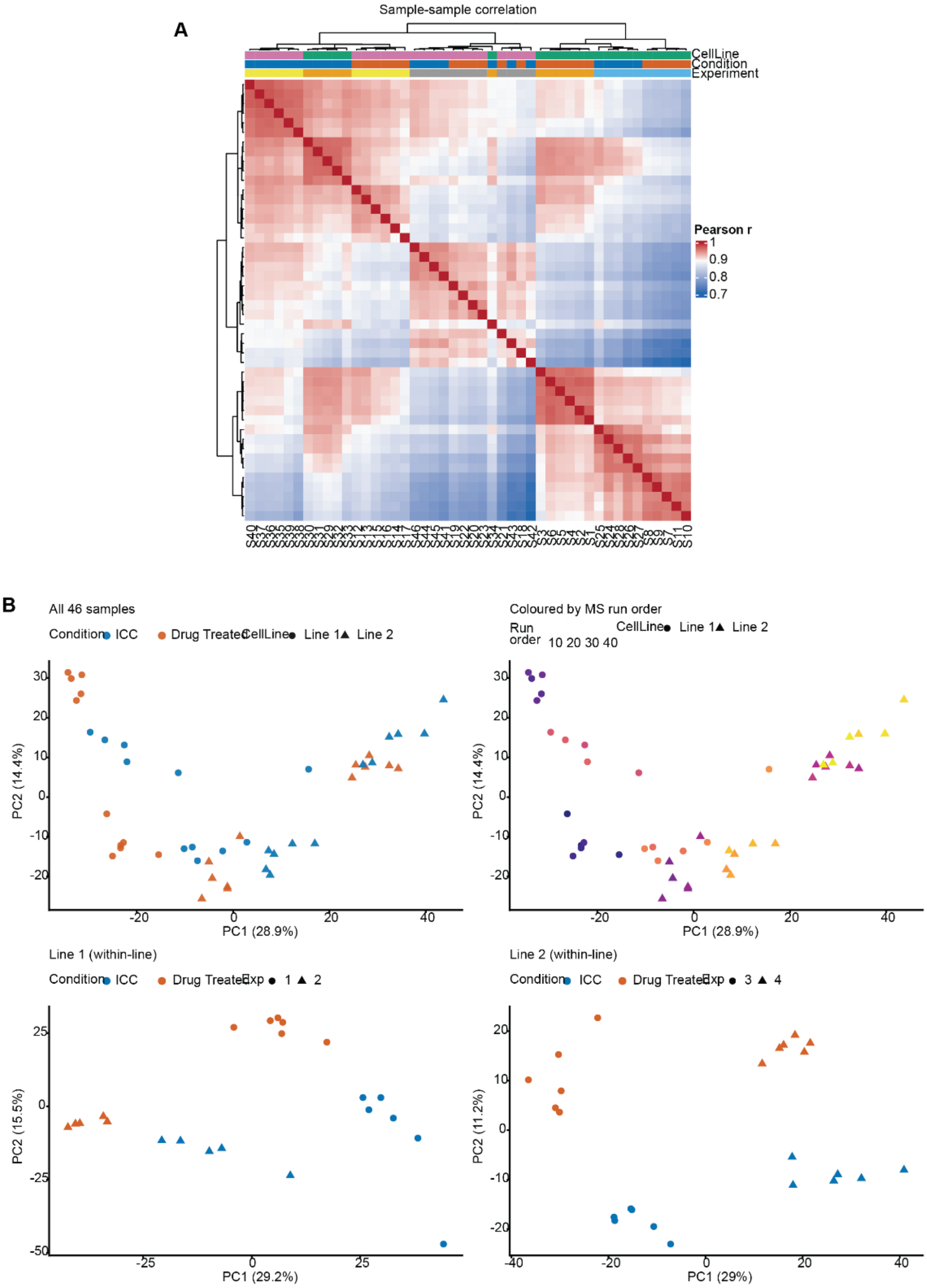


**Supplementary Figure 6.** Quality control metrics for data-dependent proteomics. **A,** Pairwise Pearson correlation of all 46 samples on shared quantified proteins, hierarchically clustered. **B,** Global PCA of all 46 samples on the imputed complete matrix, coloured by conditioned and shaped by cell line, or computed within each cell line separately, showing the drug-vs-control axis.

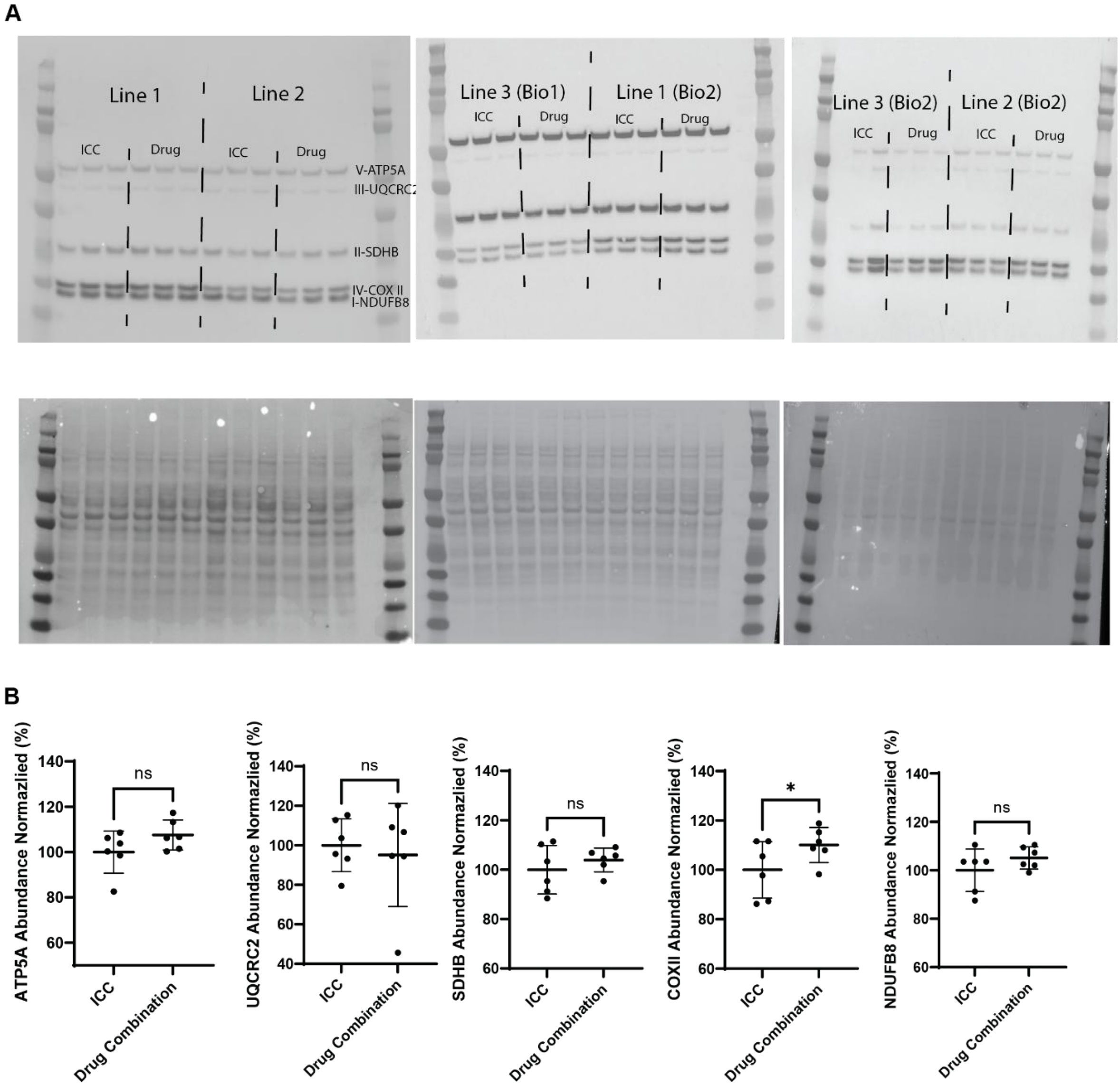


**Supplementary Figure 7**. Western blot assessment of electron transport chain (ETC) subunits in inflamed iPSC-atrial cardiomyocytes (ICC) versus drug treated. **A,** Visualisation of ETC subunits (top) versus ponceau red staining (below), dotted lines separate lines / conditions on the same gel. **B,** Quantification of experimental averages normalized to experimental control (ICC; inflamed). Unpaired two-tailed t-test statistical analysis, $P < 0.05$ (*).

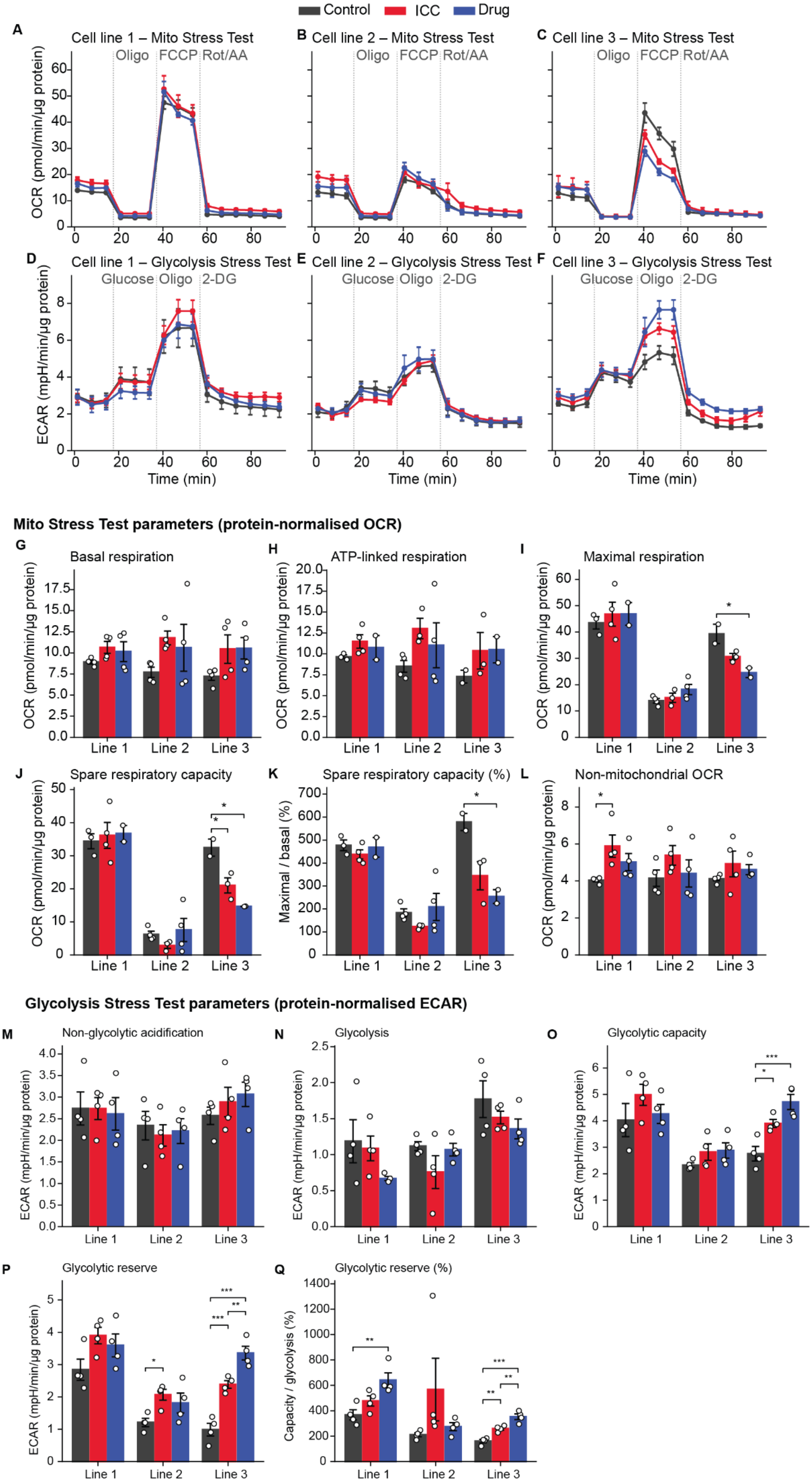

Control
ICC
Drug
A
Cell line 1 – Mito Stress Test
Oligo
FCCP
Rot/AA
OCR (pmol/min/µg protein)
0 10 20 30 40 50 60
0 20 40 60 80
B
Cell line 2 – Mito Stress Test
Oligo
FCCP
Rot/AA
0 20 40 60 80
C
Cell line 3 – Mito Stress Test
Oligo
FCCP
Rot/AA
0 20 40 60 80
D
Cell line 1 – Glycolysis Stress Test
Glucose
Oligo
2-DG
ECAR (mpH/min/µg protein)
0 2 4 6 8
0 20 40 60 80
Time (min)
E
Cell line 2 – Glycolysis Stress Test
Glucose
Oligo
2-DG
0 20 40 60 80
Time (min)
F
Cell line 3 – Glycolysis Stress Test
Glucose
Oligo
2-DG
0 20 40 60 80
Time (min)
Mito Stress Test parameters (protein-normalised OCR)
G
Basal respiration
OCR (pmol/min/µg protein)
0.0 2.5 5.0 7.5 10.0 12.5 15.0 17.5
Line 1 Line 2 Line 3
H
ATP-linked respiration
OCR (pmol/min/µg protein)
0.0 2.5 5.0 7.5 10.0 12.5 15.0 17.5 20.0
Line 1 Line 2 Line 3
I
Maximal respiration
OCR (pmol/min/µg protein)
0 10 20 30 40 50 60
*
Line 1 Line 2 Line 3
J
Spare respiratory capacity
OCR (pmol/min/µg protein)
0 10 20 30 40 50
*
*
Line 1 Line 2 Line 3
K
Spare respiratory capacity (%)
Maximal / basal (%)
0 100 200 300 400 500 600 700
*
Line 1 Line 2 Line 3
L
Non-mitochondrial OCR
OCR (pmol/min/µg protein)
0 2 4 6 8
*
Line 1 Line 2 Line 3
Glycolysis Stress Test parameters (protein-normalised ECAR)
M
Non-glycolytic acidification
ECAR (mpH/min/µg protein)
0.0 0.5 1.0 1.5 2.0 2.5 3.0 3.5 4.0
Line 1 Line 2 Line 3
N
Glycolysis
ECAR (mpH/min/µg protein)
0.0 0.5 1.0 1.5 2.0 2.5
Line 1 Line 2 Line 3
O
Glycolytic capacity
ECAR (mpH/min/µg protein)
0 1 2 3 4 5 6
***
*
Line 1 Line 2 Line 3
P
Glycolytic reserve
ECAR (mpH/min/µg protein)
0 1 2 3 4 5
*
***
**
***
Line 1 Line 2 Line 3
Q
Glycolytic reserve (%)
Capacity / glycolysis (%)
0 200 400 600 800 1000 1200 1400
**
***
**
**
Line 1 Line 2 Line 3

**Supplementary Figure 8. Protein-normalized Seahorse extracellular flux analysis of mitochondrial respiration and glycolysis in atrial iPSC-cardiomyocytes exposed to vehicle, an inflammatory cytokine combination (ICC) or ICC with Mdivi-1 & teriflunomide treatment.**

**A–C**, Oxygen consumption rate (OCR) traces from the Mito Stress Test in cell lines 1 (**A**), 2 (**B**) and 3 (**C**) under control conditions (black), after exposure to ICC (red), or ICC incubated with 10µM Mdivi-1 & 1.25µM teriflunomide (blue). Dotted lines mark the sequential injections of oligomycin (Oligo, 1.5 µmol/L), carbonyl cyanide-4-(trifluoromethoxy)phenylhydrazone (FCCP, 1 µmol/L) and rotenone/antimycin A (Rot/AA, 0.5 µmol/L each). **D–F**, Extracellular acidification rate (ECAR) traces from the Glycolysis Stress Test in cell lines 1 (**D**), 2 (**E**) and 3 (**F**), with sequential injections of glucose (10 mmol/L), oligomycin (1 µmol/L) and 2-deoxy-D-glucose (2-DG, 50 mmol/L). **G–L**, Mito Stress Test parameters derived from OCR: basal respiration (**G**; last rate before oligomycin minus non-mitochondrial OCR), ATP-linked respiration (**H**; last basal rate minus minimum rate after oligomycin), maximal respiration (**I**; maximum rate after FCCP minus non-mitochondrial OCR), spare respiratory capacity (**J**; maximal minus basal respiration), spare respiratory capacity expressed as a percentage (**K**; maximal/basal respiration × 100) and non-mitochondrial OCR (**L**; minimum rate after Rot/AA). **M–Q**, Glycolysis Stress Test parameters derived from ECAR: non-glycolytic acidification (**M**; last rate before glucose injection), glycolysis (**N**; maximum rate after glucose minus non-glycolytic acidification), glycolytic capacity (**O**; maximum rate after oligomycin minus non-glycolytic acidification), glycolytic reserve (**P**; glycolytic capacity minus glycolysis) and glycolytic reserve expressed as a percentage (**Q**; glycolytic capacity/glycolysis × 100). All rates were normalized to total protein content per well, measured by BCA assay after the assay, and are shown as absolute values (OCR in pmol/min/µg protein; ECAR in mpH/min/µg protein). Time-course data in **A–F** are mean±SEM. In **G–Q**, bars show mean±SEM, and each open circle is one technical replicate, with n=2–4 per group. Statistical comparisons were made within each cell line using one-way ANOVA with Tukey post hoc test using wells as n. *$P<0.05$, **$P<0.01$, ***$P<0.001$; comparisons without a bracket were not significant. 2-DG indicates 2-deoxy-D-glucose; ECAR, extracellular acidification rate; FCCP, carbonyl cyanide-4-(trifluoromethoxy)phenylhydrazone; ICC, 10ng/mL IL-1β, IL-6, IL-18, TNFα, IFNγ; OCR, oxygen consumption rate; Oligo, oligomycin; and Rot/AA, rotenone/antimycin A.

### Supplementary Tables.

| Coefficient | Estimate | SE | tStat | pValue |
| --- | ---: | ---: | ---: | ---: |
| Intercept | 102.46 | 0.64 | 160.29 | p<0.0001 |
| TNFa | 5.98 | 1.10 | 5.42 | p<0.0001 |
| IFNy | -4.22 | 1.35 | -3.12 | p=0.0019 |
| IL1b x IFNy | 6.36 | 1.59 | 4.00 | p<0.0001 |

**Supplementary Table 1**. Coefficients of the linear regression model to predict beat rate (BR) from the combination of cytokines, where $\mathrm{BR} \sim 1 + \mathrm{TFNa} + \mathrm{IFNy} + \mathrm{IL1b\ x\ IFNy}$. Stepwise regression eliminated all other cytokines and two-way interactions as non-significant predictors of BR. The model accounted for 8.7% of the variance in BR ($R^2 = 0.087$). Number of observations, n=595. Degrees of freedom, df=591.

| Coefficient | Estimate | SE | tStat | pValue |
| --- | ---: | ---: | ---: | ---: |
| Intercept | 112.74 | 1.91 | 59.11 | p<0.0001 |
| IL1b | -27.09 | 3.20 | -8.45 | p<0.0001 |
| TNFa | -13.66 | 2.72 | -5.02 | p<0.0001 |
| IFNy | -25.70 | 3.42 | -7.52 | p<0.0001 |
| IL1b x IFNy | 23.66 | 5.05 | 4.68 | p<0.0001 |

**Supplementary Table 2.** Coefficients of the linear regression model to predict conduction velocity (CV) from the combination of cytokines, where CV $\sim 1 + \text{IL1b} + \text{TFNa} + \text{IFNy} + \text{IL1b x IFNy}$. Stepwise regression eliminated all other cytokines and two-way interactions as non-significant predictors of CV. The model accounted for 26% of the variance in CV ($R^2 = 0.26$). Number of observations, n=505. Degrees of freedom, df=500.

| Coefficient | Estimate | SE | tStat | pValue |
| --- | ---: | ---: | ---: | ---: |
| Intercept | 102.99 | 0.78 | 132.00 | p<0.0001 |
| IL1b | 4.58 | 1.10 | 4.15 | p<0.0001 |
| IL6 | 3.70 | 1.09 | 3.39 | p=0.0007 |
| IFNy | 8.33 | 1.14 | 7.32 | p<0.0001 |

**Supplementary Table 3.** Coefficients of the linear regression model to predict the corrected field potential duration (FPDc) from the combination of cytokines, where FPDc $\sim 1 + \text{IL1b} + \text{IL6} + \text{IFNy}$. Stepwise regression eliminated all other cytokines and two-way interactions as non-significant predictors of FPDc. The model accounted for 20% of the variance in CV ($R^2 = 0.20$). Number of observations, n=587. Degrees of freedom, df=583.

### Supplementary Videos

**Video S1 & S2.** Calcium transient propagation in control engineered atrial patches.

Representative fluorescent recordings of whole cardiac patches demonstrating coordinated calcium wave propagation across an untreated hiPSC-derived atrial patch.

**Video S3 & S4.** Calcium transient propagation indicating re-entrant arrhythmia and fibrillation in atrial patches.

Representative fluorescent recordings of whole cardiac patches demonstrating chaotic calcium wave propagation and re-entrant arrhythmia across hiPSC-derived atrial patch after 24h exposure to ICC.

**Video S5 & S6.** Calcium transient propagation of 2D cardiac layers exposed to ICC (Line 8C1)

**Video S7 & S8.** Calcium transient propagation of 2D cardiac layers exposed to ICC, Mdivi-1 & teriflunomide (Line 8C1)

**Video S9.** Calcium transient propagation of 2D cardiac layer exposed to ICC (Line 100C1)

**Video S10.** Calcium transient propagation of 2D cardiac layer exposed to ICC, Mdivi-1 & teriflunomide (Line 100C1)

**Video S11.** Calcium transient propagation of 2D cardiac layer exposed to ICC (Line SCTM)

**Video S12.** Calcium transient propagation of 2D cardiac layer exposed to ICC, Mdivi-1 & teriflunomide (Line SCTM)
