## Supplementary Methods for "Targeting Mitochondrial Dynamics is Antiarrhythmic in a Human Model of Inflammatory Atrial Fibrillation"

### Expanded Materials and Methods

**Corresponding authors (*)**
Adam Hill & Jordan Thorpe
Victor Chang Cardiac Research Institute,
405, Liverpool Street
Darlinghurst,
NSW 2010
Australia
E: a.hill@victorchang.edu.au (A.P.H.)
E: j.thorpe@victorchang.edu.au (J.T.)
T: +61 (0)2 9295 8667 (A.P.H.)
F: +61 (0)2 9295 8601


### Data Availability

Single-cell RNA sequencing data, mass spectrometry data, and utilized MATLAB phase mapping and rotor detection code will be made available upon publication. All other data that support the findings of this study are available from the corresponding author on reasonable request. All research materials are listed in the Major Resources Table.

### Cell Culture and Differentiation

#### hiPSC Culture

hiPSC lines 100-C1 (Line 1) (female, age unknown) and 8-C1 (Line 2) (male, age unknown), with no karyotypical abnormalities, were generated by the Stanford Cardiovascular Institute Biobank from healthy donors. SCTi004-A (Line 3) (24 y/o male, African American descent) was purchased from STEMCELL Technologies, with extensive characterisation provided in the manufacturer’s product sheet. Mycoplasma testing was routinely carried out ever 3-4 months, all testing returned negative results. All cell lines were maintained with ReLeSR (STEMCELL Technologies, 05872) using mTeSR Plus (STEMCELL Technologies, 100-0276) on hESC pre-screened Matrigel (Corning, 354277).

#### Atrial Cardiomyocyte Differentiation and Dissociation

Atrial cardiomyocytes were generated and dissociated following the published ‘D1RA’ protocol, with key considerations. At preconditioning, 2 ng/mL BMP4 (STEMCELL Technologies, 78211.1) was used, and from day 10 onwards RPMI1640 basal medium (Thermo Fisher Scientific, 11875119) was switched to MEM α, no nucleosides (Thermo Fisher Scientific, 12561072), providing physiological calcium (1.8mM) [1].

#### Differentiation of Cardiac Fibroblasts

Cardiac fibroblasts (CFs) were differentiated from iPSCs following published protocol, without alteration [2]. The identity of CFs was confirmed by immunostaining and flow cytometry for the markers TE-7, vimentin and TCF21, increased connexin-43 expression versus neonatal immortalised foreskin fibroblasts (cell line BJ-5ta), and the ability to activate in response to 10ng/mL TGF-β1 as assessed by increased smooth muscle actin (SMA) expression levels. Banks of CFs were cryopreserved in CryoStor CS10 (STEMCELL Technologies, 07930), CFs were utilized at <P5 for all experiments in this publication.

#### Differentiation of Endothelial Cells

Endothelial cells (ECs) were differentiated from iPSCs using STEMdiff Mesoderm Induction Medium (STEMCELL Technologies, 05221), followed by the STEMdiff Endothelial Differentiation Kit (STEMCELL Technologies, 08005) according to manufacturer’s instructions. For expansion, cells were cultured on ACF Cell Attachment Substrate (STEMCELL Technologies, 7310) with STEMdiff Endothelial Expansion Medium (STEMCELL Technologies, 08007) supplemented with 1mL DBL Heparin Sodium Injection BP (5000 IU) Solution (Pfizer) per 150mL kit before sterile filtration. Endothelial identity was confirmed by flow cytometry (>89% $CD31^{+}$, VE-$cadherin^{+}$), with visual confirmation by immunostaining for the same markers, before being banked in CryoStor CS10 (STEMCELL Technologies, 07930).

### Engineered Tissue Models

#### Fabrication of PDMS Patch Inserts

Polydimethylsiloxane (PDMS; SYLGARD 184 Silicone Elastomer Kit, Dow; GMID: 04019862) was mixed at a 10:1 base-to-curing-agent ratio and degassed under vacuum until visible bubbles were removed (approximately 1 h). Moulds were placed in well plates and plasma-treated in an Expanded Plasma Cleaner (Harrick Plasma, PDC-002) on the ‘high’ setting for 30 s. Moulds were subsequently vapour-silanised using 150 µL of undiluted 3-(trimethoxysilyl)propyl methacrylate (98%; Sigma-Aldrich, 440159) placed on a separate glass slide or in a container within a vacuum chamber. Vacuum was applied for 10 min, after which the chamber was isolated and left for at least 1 h. The chamber was subsequently vented in a fume hood. PDMS was dispensed onto each mould, and the coated moulds were degassed under vacuum for several hours. The coated moulds were inverted into these wells and gently pressed down, avoiding air entrapment beneath the moulds. PDMS was cured at 60 °C for 24 h.

Before use, PDMS structures were plasma cleaned under vacuum for 5 minutes on the ‘high’ setting. PDMS structures were UV sterilised for 1 hour and incubated in PBS containing 5% bovine serum albumin and X1 antibiotic-antimycotic (Thermo Fisher Scientific, 15240062) overnight.

#### Formation and Culture of 3D Cardiac Patches

Cardiomyocytes at day 30 of differentiation were combined with CFs (<P5) and ECs (<P5) at a ratio of 80:10:10 in a pH and salt-balanced 1.6mg/mL type 1 collagen matrix (Devro, 01APA006) situated around PDMS patch inserts, final size approximately 0.8 x 0.8cm. Patches consisted of Cardiac patches were cultured for 10 days with dynamic culture in a maturation medium consisting of MEM α, no nucleosides, 4% B27 (Thermo Fisher Scientific, 17504001), 400 µM L-ascorbic acid (Thermo Fisher Scientific, A15613.22), X1 insulin-transferrin-selenium (Thermo Fisher Scientific, 41400045),

X1 non-essential amino acids (Thermo Fisher Scientific, 11140050), x1 antibiotic-antimycotic, 100 μM palmitic acid bound to B27 supplement (Sigma-Aldrich, P5585-25G), 4 nM triiodothyronine (Sigma-Aldrich, T6397-100MG), 1 μM dexamethasone (Sigma-Aldrich, D4902-25MG), 50 ng/mL vascular endothelial growth factor 165 (STEMCELL Technologies, 78159.1). Medium was exchanged daily.

### Cytokine and Pharmacological Treatments

#### Inflammatory Cytokine Cocktail

The inflammatory cytokine cocktail (ICC) comprised IL-1β (Thermo Fisher Scientific, 200-01B), IL-6 (Thermo Fisher Scientific, 200-06), IL-18 (R&D Systems, 9124-IL-050/CF), TNFα (Thermo Fisher Scientific, 300-01A), and IFNγ (Thermo Fisher Scientific, 315-05) each at 10 ng/mL, reconstituted in PBS containing 0.1% BSA (Sigma-Aldrich, A9418). Cytokines were applied at a full medium exchange, and cultures were assessed 24 hours later. Individual cytokines and combinations were prepared and applied identically for the MEA screen.

#### Pharmacological Treatments

Teriflunomide (1.25μM) (MedChemExpress, HY-15405) and Mdivi-1 (10μM) (MedChemExpress, HY-15886) were applied individually or in combination. The KCa2 (SK) channel inhibitor AP30663 (15μM) (MedChemExpress, HY-157557) was applied after re-entrant rotor activity had been established, with a baseline recording captured immediately prior to addition and a second recording taken four hours later. All compounds were tested against equivalent DMSO treated vehicle controls.

### Electrophysiology and Optical Mapping

#### Electrical Field Potential Measurements

Electrical recordings of field potentials from multilayered sheets of aCMs, CFs and ECs (80:10:10) were performed using a Maestro-PRO multi-electrode array (MEA) system (Axion Biosystems). 80,000 cells/well were seeded as 8uL drops onto Matrigel coated electrodes on CytoView (Axion Biosystems, M768-tMEA-48B) or BioCircuit (Axion Biosystems, M384-BIO-48) plates. 3 minutes spontaneous recordings were taken after 2 minutes acclimatisation (5% $CO2$, 37 degrees Celsius) using AxIS v2.5.1.10 software (Axion Biosystems) before processing with the AxIS Navigator and Cardiac Analysis Tool, utilising identical golden electrodes for analysis. Baseline recordings were taken before a full medium exchange containing either vehicle or pro-inflammatory cytokines, with treatment recordings taken 24 hours later. Analysed values are presented as a % change from the baseline recording, Fridericia rate correction used for FPDc.

#### Optical Fluorescence Calcium and Voltage Recordings

High-throughput automated recordings were acquired with a kinetic imaging cytometer (KIC) (Vala Sciences, IC200-KIC) equipped with a Plan APO 20X NA 0.75 objective, at a 200FPS sampling rate. Automated electrode placement and stimulation was carried out at 15V and 15ms pulse width. In addition to calcium or voltage dyes, cells were incubated with 5 μg/mL Hoechst 33342 for segmentation and analysis using Cyteseer software v3.0.1.0 (Vala Sciences); output CSV files were subsequently analysed using the KICA script as detailed in [3]. For analysis, 50 random cells were selected per experiment and condition using the Python function extract_random_rows.

Cardiac patches and 12-well 2D cell layers were assessed using the BV-XB1 mesoscope (SciMedia), equipped with a MiCAM03 N256 camera (SciMedia, MC03-N256), 1X condenser (CDAD-HL, SciMedia), Nikon Plan Apo 1X lens (SciMedia, 10450028), and 466/40nm (SciMedia, 466-40-50) and 525/50nm (SciMedia, 525/50-50) excitation/emission filters, with an acquisition speed of

500FPS. Mesoscope recordings were processed as described below in Phase Mapping and Phase Singularity Detection.

For calcium transient recordings, hiPSC-cardiomyocytes were incubated with 2.5μM (KIC) or 5μM (BV-XB1) Cal-520® AM (AAT Bioquest, 21130) for 30 minutes at 37°C and 5% $CO_2$. For voltage recordings, FluoVolt dye (Thermo Fisher Scientific, F10488) was prepared as per the manufacturer’s instructions for BV-XB1 (spontaneous recordings), or at X0.5 concentration for KIC experiments (2hz pacing, 20 seconds). Pre-recording, cells were transferred to MEM α, no phenol red (Thermo Fisher Scientific, 41061029) and acclimatised for 15 minutes in a live-cell chamber set to 37°C and 5% $CO_2$.

### Phase Mapping and Phase Singularity Detection

Before performing rotor quantification on engineered heart tissue recordings from the SciMedia system, high-quality signals were generated by first applying pixel binning, gaussian smoothing, signal detrending and low pass signal filtering. Intermediary signal and spatial information such as conduction velocity and action potential duration were extracted from the clean signals using previously published methods[4]. Phase map outputs were created using the Hilbert transform, converting the clean signals into the phase domain to simplify rotor detection. Processing and analysis were performed using MATLAB R2021b.

Post-phase mapping, the recording was analysed for rotor quantity, lifetime duration and points of origin. Rotor quantification and analysis were performed using previously established methods [5, 6].

### Imaging and Cytometry

#### Immunostaining

2D samples for immunostaining were fixed in 4% paraformaldehyde (PFA) (ProSciTech, C004) for 10 minutes at room temperature (RT) before three washes in PBS, followed by permeabilisation and blocking in blocking buffer (PBS with 0.1% Triton-X100 (Sigma-Aldrich, X100) and 4% goat serum (Sigma-Aldrich, G9023)) for 1hr, with Triton omitted for surface staining. For sarcomere proteins, Triton-X100 was exchanged for 0.1% Tween 20 (Sigma-Aldrich, P1379). Incubation of primary antibodies was carried out in blocking buffer overnight at room temperature, with primary stained samples washed in triplicate in PBS before the application of secondary antibodies in blocking buffer for 1hr at RT. Secondary antibody stain was exchanged for PBS containing DAPI 1μg/mL (Sigma-Aldrich, D9542) for 10 minutes, followed by PBS washes in triplicate and storage in PBS.

Where 3D staining was performed, blocking buffer consisted of 0.25% Triton-X100 and primary staining was extended to 48 hours with the use of a benchtop rocker to ensure antibody penetration into the samples. Antibodies and concentrations used are provided in the major resources table.

Imaging was carried out using either an Opera Phenix (PerkinElmer) spinning disk confocal microscope (equipped with 2 x 16-bit sCMOS cameras) or an LSM900 confocal microscope (Zeiss).

#### Assessment of Sarcomere Integrity

Assessment of sarcomere integrity was carried out using MorphoScript as described in the original publication [7]. The combination function was used to isolate individual cells to create a mask, with the automated model used to classify cell shape, sarcomere integrity and length. Manual assessment of images was performed to set cut-offs for highly organised (≥0.8), moderately organised (>0.6–0.79) and poorly organised sarcomeres (<0.6). Sarcomeres were assessed with cardiac troponin (rabbit) in Figure 4H, and α-actinin (mouse) for Figure 7 to facilitate TOMM20 (rabbit) co-staining.

### Assessment of Mitochondrial Content and Network Density

Mitochondrial morphology was quantified from TOMM20 and α-actinin immunofluorescence images using CellProfiler (version 4.2.6). Images were separated into mitochondrial, α-actinin and nuclear channels. Tubular mitochondrial structures were enhanced using the EnhanceOrSuppressFeatures module with the neurite tubeness method and a smoothing scale of 2.0. TOMM20-positive objects were segmented using global three-class Otsu thresholding, assigning the intermediate-intensity class to the foreground, with a threshold correction factor of 0.7 and threshold smoothing scale of 1.3488.

Nuclei were identified using global two-class Otsu thresholding, with a threshold correction factor of 1.0 and an accepted diameter range of 100–500 pixels. Touching nuclei were distinguished by shape and separated using intensity-based dividing lines; nuclei outside the specified size range or touching the image boundary were excluded. The α-actinin channel was smoothed using a Gaussian filter. Cell regions were subsequently identified by propagation from nuclear seeds using the smoothed α-actinin image, with global three-class Otsu thresholding, the intermediate-intensity class assigned to background, a threshold correction factor of 0.1 and a regularisation factor of 1. Holes within cell regions were filled.

Segmented mitochondrial objects were converted to a binary image and skeletonised using MorphologicalSkeleton. Skeleton objects were identified using a manual threshold of 0.01 and threshold smoothing scale of 1.3488, without declumping or hole filling. Mitochondrial and skeleton objects were assigned to their corresponding cell regions using RelateObjects. Total mitochondrial area per cell was calculated by multiplying mean mitochondrial object area by mitochondrial object count. Similarly, total skeleton-object area per cell was calculated by multiplying mean skeleton-object area by skeleton-object count. Mitochondrial density and mitochondrial network density were calculated by normalising total mitochondrial area and total skeleton-object area, respectively, to the corresponding cell area.

### Flow Cytometry

Cells were fixed with 2% PFA for 10 minutes at RT, washed once in PBS, centrifuged (500xg for 5 min) and then incubated with primary antibody in FACS buffer (X1 PBS, 2.5mM EDTA, 4% goat serum, 0.1% triton-X100 for intracellular targets) for 1hr at RT. Cells were then washed twice with PBS and, if required, incubated with secondary antibody for 1hr at RT in FACS buffer; upon the final resuspension cells were stained with Hoechst 33342 5µg/mL (Sigma-Aldrich, B2261-25MG) in FACS buffer. Samples were analysed using a CytoFLEX Flow Cytometer (Beckman Coulter), with 10,000 events collected for each sample. Data were collected using CytExpert software and analysed using FlowJo software (Becton Dickinson).

### Protein Isolation

Cells were kept on ice and lysed in RIPA buffer (1X) supplemented with EDTA-free protease (MedChemExpress, HY-K0010) and phosphatase inhibitors (MedChemExpress, HY-K0022), collected lysates were mixed thoroughly and sonicated for 5 seconds at 25% amplitude using Branson Tapered Microtip for 1/2" Sonifier Tapped Horns, 1/8" dia (Cole-Parmer, EW-04715-83) attached to Branson Disruptor Horn for Sonifiers 1/2" Dia Stepped and Tapped (Cole-Parmer, 1258032) using the Branson SFX550 Sonifier With 3/4" Horn 550 W 20 KHz 240 VAC. Protein samples were stored at −20°C until further processing. Protein concentrations were assessed via BCA assay (Thermo Fisher Scientific, 23227) against an albumin standard curve, with measurements taken on a PHERAstar microplate reader (BMG Labtech).

### Western Blotting

Protein samples (10–20 µg) were incubated at 65 degrees Celsius for 10 minutes before being separated by sodium dodecyl sulfate–polyacrylamide gel electrophoresis (SDS-PAGE) using

NuPAGE 4–12% Bis-Tris gels (Thermo Fisher Scientific, NP0336BOX) with NuPAGE MOPS SDS Running Buffer (Thermo Fisher Scientific, NP0001). Electrophoresis was performed at 120 V for 80 min. Proteins were transferred onto nitrocellulose membranes using the Trans-Blot Turbo Transfer System and Trans-Blot Turbo Transfer Packs (Bio-Rad, 1704158) at 1.3 A and 25 V for 7 min. Precision Plus Protein Standards (Bio-Rad, 161-0374) were used as molecular weight markers.

Following protein transfer, nitrocellulose membranes were stained with Ponceau S solution (Thermo Fisher Scientific, A40000279) to assess total protein loading. Membranes were subsequently washed three times for 5 min each with Tris-buffered saline containing Tween-20 (TBST) prior to primary antibody incubation.

Membranes were blocked in 5% (w/v) non-fat dry milk (Bacto Laboratories, 232100) in Tris-buffered saline containing 0.1% Tween-20 (TBST), followed by incubation with primary antibodies against proteins of interest (Total OXPHOS Human WB Antibody Cocktail, Abcam, ab110411, 1:2000) and horseradish peroxidase (HRP)-conjugated secondary antibody (Abcam, ab97023, 1:5000). Protein bands were detected using SuperSignal West Pico PLUS Chemiluminescent Substrate (Thermo Fisher Scientific, 34580), according to the manufacturer's instructions.

Chemiluminescent signals were captured using a ChemiDoc MP Imaging System (Bio-Rad), and protein band intensities were quantified by densitometric analysis using ImageJ software (National Institutes of Health, USA).

### Dissociation and Preparation of 3D Cardiac Tissues

Cardiac patches were collected in 1× PBS, sectioned into four equal pieces and held at 4 °C during collection. Pieces were transferred to 2 mL Eppendorf tubes maintained on ice. Patches were dissociated in 400 µL per patch of VCCRI-ZyMix-4, the in-house Cardiomyocyte Dissociation Buffer described previously[8], comprising 12.5 U/mL papain (Cat. #10108014001, Sigma-Aldrich), 0.5 mM L-cysteine (97%; CAS 52-90-4), 132.5 U/mL collagenase II (Cat. #LS004176, Worthington), 0.5% bovine serum albumin (Cat. #A7906, Sigma-Aldrich), 0.025 mg/mL DNase I (Cat. #10104159001, Sigma-Aldrich) and 0.1 U/mL dispase (Cat. #07913, STEMCELL Technologies), prepared in DMEM containing L-glutamine, sodium pyruvate and 4.5 g/L glucose (Cat. No. 11995065, Thermo Fisher Scientific). Tubes were incubated in a thermoregulated Eppendorf mixer (900 rpm) at 37 °C for 40 to 45 minutes, with vigorous manual shaking (20 repetitions) every 15 minutes. Digestion volume and duration were increased relative to hiPSC-derived cardiomyocyte monolayers to account for the collagen matrix and the thickness of the 3D patch.

After the first 15 to 20 minutes of digestion and shaking, 1 mL of ice-cold FACS buffer (1× PBS, 2% heat-inactivated FBS, 2 mM EDTA, pH 7.9) was added. The supernatant was filtered through a 100 µm pluriStrainer Mini (Order No. 43-10100-50, pluriSelect) into a fresh 2 mL tube, centrifuged at 500 × g for 5 minutes at 4 °C, and the pellet flicked and resuspended in 500 µL ice-cold FACS buffer (fraction 1). A second digestion of the residual tissue was performed in 400 µL VCCRI-ZyMix-4 for a further 20 minutes at 37 °C under identical agitation, quenched and recovered as above (fraction 2). The two fractions were combined (approximately 1.2 mL), centrifuged at 500 × g for 5 minutes at 4 °C, and the supernatant removed to leave a final suspension of approximately 100 µL.

### Viability Assessment

Viability was assessed immediately on freshly dissociated, unfixed cells. A Live/Dead staining mix was prepared in 1× PBS containing 0.5 µM calcein-AM (Cat. #C3100MP, Thermo Fisher Scientific) and 1 µg/mL propidium iodide (PI; Cat. #P4170, Sigma-Aldrich). Three hundred microlitres of staining mix was added to 0.5 to $1 \times 10^6$ cells and incubated for 10 minutes at 37 °C protected from light, after which 0.3 mL of FACS buffer was added, giving a final volume of approximately 600 µL. Single-stain controls were used for compensation and gating. Viability was quantified by flow cytometry as the proportion of calcein-AM-positive, PI-negative cells [8], and independently confirmed by automated cell counting on a LUNA-FX7 Automated Cell Counter (Logos Biosystems) using acridine orange/propidium iodide (AO/PI) staining. AO/PI staining was used only for automated cell counting; flow cytometric viability assessment and sorting used the calcein-AM/PI Live/Dead mix described above.

#### Live-Cell Fluorescence-Activated Cell Sorting (FACS)

Viable single cells were sorted on a BD FACSAria III Cell Sorter (BD Biosciences) fitted with an ND2 filter and a 100 µm nozzle, selected to accommodate large cardiomyocytes as described [9]. FSC-H versus FSC-A, FSC-H versus FSC-W and SSC-H versus SSC-W cytograms were used to discriminate and gate out doublets and cell aggregates during sorting. Cells were first gated for singlets, then for Live/Dead status on the basis of calcein-AM (B530-A) fluorescence intensity and PI (YG610-A) exclusion as described [9], and calcein-AM-positive, PI-negative single cells were collected into 2% BSA in 1× PBS. An event concentration of <1,000 events/second was used, and 100,000 total events were recorded per sample. Data were acquired using BD FACSDiva Software (RRID:SCR_001456) and analysed using FlowJo Portal (version 10.8.1, BD).

#### Transcriptomics

#### scRNA-seq Library Preparation and Sequencing

Live cell sorting and scRNA-seq were performed using instrumentation and services provided by the Garvan Genomics Platform.

For each (sample/treatment/condition), 20,000 cells were targeted and captured using the Chromium GEM-X Universal 3' Gene Expression v4 4-plex (10x Genomics, Cat# PN-1000779). Libraries were prepared according to the manufacturer's instructions (CG000731).

Sequencing was performed on an Illumina NovaSeq™ 6000 System (Illumina, Cat# 20012850) using the NovaSeq 6000 S2 Reagent Kit (100 cycles; Illumina, Cat# 20028316), to an estimated sequencing depth of 120,000 reads per cell.

#### scRNA-seq Analysis

Data import and initial processing:

Gene-by-cell count matrices generated using Cell Ranger were imported into R using the Read10X function from the **Seurat (v5.6.0)** package. Control and cytokine-treated samples were initially processed independently and converted to Seurat objects using CreateSeuratObject (**Seurat v5.6.0**).

Doublet identification:

Doublets were identified independently within the control and cytokine-treated datasets using **DoubletFinder (v2.0.4)**. Prior to doublet detection, each dataset was log-normalized using NormalizeData (**Seurat v5.6.0**), and the 2,000 most variable genes were identified using the variance-stabilizing transformation (vst) method with FindVariableFeatures (**Seurat v5.6.0**). Expression values were scaled using ScaleData (**Seurat v5.6.0**) and principal component analysis (PCA) was performed using RunPCA (**Seurat v5.6.0**). Uniform Manifold Approximation and Projection (UMAP) was calculated using the first 10 principal components with RunUMAP (**Seurat v5.6.0**).

DoubletFinder parameter sweeps were performed using the first 10 principal components. The expected doublet rate was set to 7.5% of the total number of cells in each dataset. Doublets were classified using doubletFinder (**DoubletFinder v2.0.4**) with pN = 0.25, pK = 0.09, and the expected number of doublets calculated from the assumed 7.5% doublet rate.

Following independent processing, the control and cytokine-treated Seurat objects were merged using merge (**Seurat v5.6.0**). Cells with fewer than or equal to 200 detected genes (nFeature_RNA ≤ 200) and mitochondrial content higher than 25% were excluded from subsequent analysis.

Sex prediction and expression preprocessing:

Cell sex was predicted using the classifySex function from the **speckle (v0.0.3)** R package, specifying the human genome (genome = "Hs"). Sex predictions were added to the Seurat metadata and used as a covariate during downstream data scaling.

The combined dataset was normalized using NormalizeData (**Seurat v5.6.0**), variable features were identified using FindVariableFeatures (**Seurat v5.6.0**), and expression values were scaled using ScaleData (**Seurat v5.6.0**), with the predicted sex variable (speckleSexPrediction) regressed from the scaled expression matrix. PCA was subsequently performed using RunPCA (**Seurat v5.6.0**).

Dataset integration, clustering and dimensionality reduction:

Sample integration was performed using Seurat's canonical correlation analysis (CCA) integration workflow with IntegrateLayers and CCAIntegration (**Seurat v5.6.0**), using the PCA representation as the input reduction and storing the integrated representation as integrated.cca. RNA assay layers were subsequently joined using JoinLayers (**Seurat v5.6.0**).

To further account for variation associated with predicted sex, Harmony was applied to the CCA-integrated representation using RunHarmony (**harmony v1.2.3**), with speckleSexPrediction specified as the grouping variable. A shared nearest-neighbour graph was constructed from the Harmony representation using FindNeighbors (**Seurat v5.6.0**), and graph-based clustering was performed using FindClusters (**Seurat v5.6.0**) at resolutions of 0.05, 0.2, 0.5 and 2. UMAP dimensionality reduction was calculated from the Harmony representation using the first 30 dimensions with RunUMAP (**Seurat v5.6.0**).

Differential gene-expression analysis:

Differential expression between control and cytokine-treated cells was assessed separately within each cell cluster. The final differential-expression analysis used clusters derived from the Harmony-integrated data at a clustering resolution of 2.

For each cluster, cells belonging to the control and cytokine conditions were selected and raw RNA counts were extracted from the Seurat object using GetAssayData (**Seurat v5.6.0**). These were converted to a SingleCellExperiment object using the **SingleCellExperiment (v1.24.0)** package and transcripts-per-million (TPM) values were calculated using calculateTPM (**scater v1.30.1**). TPM values were transformed as log2(TPM + 1) prior to differential-expression modelling.

Genes were retained for analysis when detected in greater than 10% of cells. Differential expression was then evaluated using the MAST hurdle model (**MAST v1.28.0**). The number of expressed genes per cell was calculated, standardized and included in the model as the cngeneson covariate to account for differences in cellular detection rate. Condition was modelled together with this covariate using:

~ condition + cngeneson

with cytokine-treated cells specified as the reference condition and control cells as the comparison condition. Statistical significance for the condition effect was evaluated using the likelihood-ratio test implemented in MAST. Resulting P values from the hurdle component were corrected for multiple testing using the false discovery rate (FDR) procedure. Differential-expression results additionally included MAST model coefficients, confidence intervals and condition-specific mean normalized expression values.

Software versions used: Seurat 5.6.0, DoubletFinder 2.0.4, Speckle 0.0.3, harmony 1.2.3, SingleCellExperiment 1.24.0, scater 1.30.1, MAST 1.28.0

### Over-Representation Analysis of Transcriptomic Data

Genes with a log2 fold change >0.5 were assessed by over-representation analysis (ORA) using Enrichr against the GO Biological Process, GO Cellular Component and Reactome libraries. All terms reported passed a false discovery rate filter of <0.05.

### Cross-Validation Against Patient Atrial Appendage Consensus Signatures

**Comparison dataset.** Differentially expressed genes from the cardiomyocyte contrast were compared with the atrial fibrillation consensus signatures (AF-CS) reported by Gómez-Ochoa *et al.*, a meta-analysis of 15 transcriptomic studies comprising 534 atrial samples (353 AF, 181 sinus rhythm)[10]. Complete gene rankings for the left and right atrial appendage signatures (L-CS and R-CS) were obtained from the supplementary material of that study and comprised 21,722 and 11,435 genes respectively. In those tables the column reporting the pooled Fisher statistic is Benjamini–Hochberg adjusted; thresholding it at 0.05 returned 650 (LAA) and 203 (RAA) genes.

**Gene selection.** Genes were selected from aCMs in our study on effect size alone, as $|\log_2 \text{ fold change}| > 0.5$, yielding 4,048 genes (1,415 increased and 2,633 decreased in ICC). No significance filter was applied. Robustness was assessed across thresholds of 0.5, 0.75, 1.0 and 1.5.

**Shared gene universe.** The three datasets interrogate different transcriptomes (12,620, 21,722 and 11,435 genes). All analyses were therefore restricted to the intersection of the single-cell universe with the relevant published universe, 11,898 genes for LAA and 9,253 for RAA, so that genes not testable on both platforms were excluded. Under this restriction, 490 of 650 LAA genes (75.4%) and 167 of 203 RAA genes (82.3%) remained testable.

**Overlap enrichment.** Enrichment of consensus genes within the cardiomyocyte gene set was assessed by one-sided Fisher exact tests within the shared universe, reported as conditional maximum-likelihood odds ratios with 95% confidence intervals. Sensitivity to threshold choice was examined by varying the effect-size cut-off applied to the cardiomyocyte data and, separately, by replacing the consensus signature with the top 100, 250, 500 and 1,000 positions of the consensus ranking. Overlap was additionally stratified by the $2 \times 2$ factorial of direction of change in each dataset, giving two concordant and two discordant pairings per chamber.

**Direction and effect-size agreement.** For genes shared between the cardiomyocyte set and each consensus signature, agreement in the direction of change was assessed by two-sided exact binomial tests against a null proportion of 0.5, with Clopper–Pearson confidence intervals, and agreement in magnitude by Spearman rank correlation.

**Threshold-free analyses.** Pre-ranked gene set enrichment analysis was performed by testing the increased- and decreased-in-ICC gene sets against each consensus ranking, ordered by the published directed statistic (sign of mean log fold change $\times$ $-\log_{10}$ adjusted p-value), using the weighted Kolmogorov–Smirnov enrichment score. Rank–rank hypergeometric overlap was computed between the complete cardiomyocyte ranking, ordered by $\log_2$ fold change, and the consensus ranking, using a stepwise hypergeometric test in increments of 100 genes with Benjamini–Hochberg correction applied across the resulting grid.

**Control for detection bias.** Genes with large effect sizes in the single-cell data were more highly expressed than the remainder, and mean expression was itself weakly associated with rank in the consensus signature (Spearman $\rho = 0.11$ for LAA and 0.09 for RAA), so an unstratified null would overstate the expected overlap. Overlap and enrichment analyses were therefore repeated against null distributions constructed from background gene sets drawn without replacement from the shared universe and matched to the query set on mean-expression vigintile (10,000 draws for overlap tests, 2,000 for enrichment scores). Reported enrichment scores are interpreted relative to the mean of this matched null rather than relative to zero.

**Multiple testing and software.** The Benjamini–Hochberg procedure was applied within each family of tests. Analyses were performed in Python using numpy, pandas, scipy and statsmodels, with random seeds fixed.

### Proteomics

#### Sample Preparation and LC-MS/MS Acquisition

Samples were reduced (5 mM DTT, 37 °C, 30 min), alkylated (10mM IA, RT, 30 min), and incubated with trypsin at 37 °C overnight. Samples were desalted with two SDB-RPS disks (Empore, Sigma Cat#66886-U) packed in a 200 μL pipette tip as described previously [11]. Extracted peptides from each clean-up were reconstituted in 10 μL 0.1% (v/v) formic acid, 0.05% (v/v) heptafluorobutyric acid and 2% acetonitrile in water.

Digest peptides were separated by nanoLC using an Ultimate nanoRSLC UPLC and autosampler system (Dionex, Amsterdam, Netherlands). Samples (2.5 µl) were concentrated and desalted onto a micro C18 precolumn (300 µm x 5 mm, Dionex) with H2O:CH3CN (98:2, 0.1 % TFA) at 15 µl/min. After a 4 min wash the pre-column was switched (Valco 10 port UPLC valve, Valco, Houston, TX) into line with a fritless nano column (75µ x ~30 cm) containing C18AQ media (1.9µ, 120 Å Dr Maisch, Ammerbuch-Entringen Germany). Peptides were eluted using a linear gradient of H2O:CH3CN (98:2, 0.1 % formic acid) to H2O:CH3CN (64:36, 0.1 % formic acid) at 200 nl/min over 90 min. High voltage 2000 V was applied to low volume Titanium union (Valco) and the tip positioned ~ 0.5 cm from the heated capillary (T=275°C) of a Orbitrap Fusion Lumos (Thermo Electron, Bremen, Germany) mass spectrometer. Positive ions were generated by electrospray and the Fusion Lumos operated in data dependent acquisition mode (DDA).

A survey scan m/z 350-1750 was acquired in the orbitrap (resolution = 120,000 at m/z 200, with an accumulation target value of 400,000 ions) and lockmass enabled (m/z 445.12003). Data-dependent tandem MS analysis was performed using a top-speed approach (cycle time of 2s). MS2 spectra were fragmented by HCD (NCE=30) activation mode and the ion-trap was selected as the mass analyzer. The intensity threshold for fragmentation was set to 25,000. A dynamic exclusion of 20 s was applied with a mass tolerance of 10ppm.

Peak lists were generated using Mascot Daemon/Mascot Distiller (Matrix Science, London, England) using default parameters and submitted to the database search program Mascot (version 3.1, Matrix Science). Search parameters were: Precursor tolerance 4 ppm and product ion tolerances ± 0.5 Da; Met (O) carboxyamidomethyl-Cys specified as a variable modification; enzyme specificity was trypsin; 1 missed cleavage was allowed; and UniProt (January 2024) was searched.

#### Proteomics Data Processing and Analysis

Forty-six samples (two lines, two differentiations per line, 5–6 replicates per condition per differentiation) comparing drug-treated with vehicle-treated cytokine-exposed tissue were analysed by label-free quantification. Spectra were searched in MaxQuant 2.6.8.0 against the human UniProt reference proteome (UP000005640) with 1% protein- and PSM-level FDR, match-between-runs enabled, and an LFQ minimum ratio count of 2.

All downstream analyses were performed in R 4.3.3 with Bioconductor 3.18. Sample-to-column mapping was validated 1:1 against the sample sheet before analysis. From 4,637 protein groups, 136 reverse, contaminant and identified-by-site entries and 280 single-peptide groups were removed. A valid-value filter, requiring quantification in ≥70% of samples in at least one condition and applied per line, retained 3,724 proteins in Line 1 and 3,236 in Line 2, with 3,127 tested in both.

Log2 MaxLFQ intensities were median-centred. Missingness (18.1%) was confirmed to be left-censored (Spearman $\rho = -0.72$ between mean intensity and missing fraction), so differential expression was computed on non-imputed data. In parallel, a left-censored downshift imputation was applied as a sensitivity analysis and for methods requiring complete matrices (principal component analysis and hierarchical clustering): missing values in each sample were drawn from a normal distribution centred 1.8 standard deviations below that sample's mean observed log2 intensity, with a width of 0.3 standard deviations (random seed 1234).

Differential expression was assessed with limma (v3.58.1). Each line was modelled separately (~ Condition) with duplicateCorrelation blocking on differentiation, and a combined model (~ CellLine + Condition), with the same blocking, was fitted on the commonly tested proteins. Significance required a Benjamini–Hochberg adjusted $P < 0.05$ and |log2 fold change| > 0.585 (1.5-fold).

Over-representation analysis used the detected proteome as background. Gene set enrichment analysis (GSEA) was run on all commonly tested proteins ranked by the combined-model moderated t statistic, using clusterProfiler (v4.10.0; gseGO) for Gene Ontology and ReactomePA (v1.46.0; gsePathway) for Reactome, both implemented through the fgsea algorithm (v1.28.0) with exact p-value estimation (eps = 0) and a fixed seed (1234). Gene symbols were mapped to Entrez Gene identifiers with org.Hs.eg.db; where several proteins mapped to one identifier, the entry with the largest $|t|$ was retained. Gene sets were drawn from Gene Ontology (GO.db and org.Hs.eg.db v3.18.0; GO release 2023-07-27, Entrez Gene annotation 2023-09-11) and Reactome (reactome.db v1.86.2; Reactome release 86). Gene sets were considered enriched at Benjamini–Hochberg adjusted $P < 0.05$. For display, redundant GO terms were collapsed with clusterProfiler simplify() (semantic-similarity cutoff 0.7; GOSemSim v2.28.0), retaining the most significant term in each cluster.

### Measurement of mitochondrial respiration and glycolytic function

Mitochondrial respiration and glycolytic function were measured using a Seahorse XFe96 Analyzer (Agilent Technologies). Differentiated aCMs were seeded at $25 \times 10^3$ cells per well in XF96 cell culture microplates and allowed to adhere for 6 days. Cells were treated with vehicle, ICC + vehicle, or the combination of Mdivi-1 (10 µM) and teriflunomide (1.25 µM) for 24 h before the assay. The sensor cartridge was hydrated overnight at 37 °C in a non-$CO_2$ incubator in XF Calibrant. One hour before the assay, cells were washed twice and incubated at 37 °C in a non-$CO_2$ incubator in the appropriate assay medium.

For the Mito Stress Test, cells were incubated in Seahorse XF DMEM (pH 7.4) supplemented with 10 mM glucose, 1 mM sodium pyruvate and 2 mM L-glutamine. Oxygen consumption rate (OCR) was measured at baseline and after sequential injection of oligomycin (1.5 µM), FCCP (1 µM) and rotenone/antimycin A (0.5 µM each). From these measurements, basal respiration, ATP-linked respiration, proton leak, maximal respiration, spare respiratory capacity and non-mitochondrial oxygen consumption were calculated.

For the Glycolysis Stress Test, cells were incubated in Seahorse XF DMEM (pH 7.4) supplemented with 2 mM L-glutamine and no glucose or pyruvate. Extracellular acidification rate (ECAR) was measured at baseline and after sequential injection of glucose (10 mM), oligomycin (1 µM) and 2-

deoxy-D-glucose (50 mM). From these measurements, glycolysis, glycolytic capacity, glycolytic reserve and non-glycolytic acidification were calculated.

After completion of the assay, the XF96 plate was washed with PBS and digested overnight with 1 M NaOH at 4 °C. Following dilution (1:2 v/v), total protein concentration was measured by BCA assay (ThermoFisher Scientific) and data normalised to total protein per well. To account for cell line differences, data were further normalized to the vehicle control averaged data. Data were analysed using Seahorse Wave Pro v.2.6.4 (Agilent Technologies) and are presented as mean ± SEM from x3 cell lines, with 2-4 technical replicates.

### Statistical Analysis

Statistical analyses were performed in GraphPad Prism 11.1.0, R 4.3.3, and MATLAB R2021B unless stated otherwise. Analysis of MEA data was carried out utilizing a mixed effects model and visualised with Superviolin Plot [12]. scRNAseq data was evaluated using the likelihood-ratio test implemented in MAST[13]. Resulting P values from the hurdle component corrected for multiple testing using the false discovery rate procedure. Statistical analysis of sarcomere organisation in figure 3 was carried out by two-tailed Mann-Whitney t-test. Assessments of mitochondrial network density, mitochondrial area, calcium transient quantification and sarcomere organisation in figures 6 & 7, were carried out by One-Way ANOVA with Dunnett correction for multiple comparisons. Assessment of rotor origin sites was performed by an analysis of outliers using ROUT ($Q = 1\%$), then an unpaired one-tailed Mann-Whitney t tests with effect sizes reported as Cohen d. Analysis of Seahorse data was carried out using a ratio-paired t-test with Holm correction. For western blot quantification in Supplementary Figure 8, an unpaired two-tailed t-test statistical analysis was carried out.

Symbols denote *$P < 0.05$, **$P < 0.01$, ***$P < 0.001$, ****$P < 0.0001$; ns, not significant. Data are mean ± SD unless stated otherwise.
